# Thalamic neurotensin signaling in the central amygdala promotes punishment resistance

**DOI:** 10.64898/2026.12.17.774337

**Authors:** Valentina Olivera-Pasilio, Alonso Diaz Martínez, Kaibo Zhang, Joshua Lange, Sara Vargas, Seth David, Sirin Jitklongsub, Callista Polasek, Wanyi Guo, Yulong Li, Yuta Senzai, Reesha Patel, Hao Li

## Abstract

The ability to persist in the face of adversity is fundamental to adaptive behavior but can become maladaptive in psychiatric conditions. How the brain regulates the extent to which punishment suppresses ongoing behavior remains poorly understood. Here we show that punishment itself recruits a neural mechanism to limits its own suppressive effect on reward seeking. Using a motivational conflict task, we show that escalating footshock punishment at reward collection progressively increases hesitation before mice ultimately cease seeking reward. We identify a population of neurotensin (NT) neurons in the anterior paraventricular thalamus (aPVT) that encodes punishment salience in an intensity- and experience-dependent manner. Optogenetic activation of aPVT^NT^ terminals in the central amygdala (CeA) increases the maximum shock intensity mice tolerate to obtain sucrose, whereas inhibition decreases it. We further found that footshock, but not reward-seeking nosepokes nor reward consumption, causes NT release from aPVT terminals in the CeA, where NTSR1 signaling promotes punishment resistance by limiting the contribution of punishment to neural representations of conflicting outcomes. Moreover, we found that CeA NTSR1 signaling regulates the balance between active and passive defense by differentially modulating an amygdala-brainstem circuit during fear conditioning, suggesting that NTSR1 signaling may promote punishment resistance by constraining active defensive responses that compete with reward pursuit. Together, these findings identify a thalamic neuropeptide signal through which punishment limits its own suppressive effect on reward seeking and provide a biological framework for understanding how adaptive persistence can become maladaptive.

## Main

An animal that encounters danger while foraging may still approach the same food source on its next visit. What determines whether the animal returns at all? The persistence of an action despite its adverse consequences is known as punishment resistance^1,2^. Such resistance can be adaptive when animals must risk harm to feed or protect their offspring^3–6^. However, it can become maladaptive in psychiatric conditions such as addiction^7–10^, gambling disorder^11^, obsessive-compulsive disorder^12,13^, and eating disorders^14^, in which harmful behaviors persist despite severe adverse consequences. Understanding how the brain regulates punishment resistance may therefore reveal how adaptive persistence gives rise to maladaptive behavior in psychiatric disorders.

Punishment resistance is often attributed to the value of a reward relative to its cost or to habits that make behavior less sensitive to its consequences^15,16^. Yet individuals can differ in punishment resistance despite comparable levels of reward seeking and conditioned fear^17–23^. Even within an individual, resistance varies with the form of punishment, internal state and prior experience^22,24–32^. These findings suggest that the extent to which punishment suppresses behavior is itself subject to neural regulation. Can the same adverse outcome that discourages a behavior also engage a neural process that sustains it?

The paraventricular nucleus of thalamus (PVT), a dorsal midline thalamic nucleus, is well positioned to arbitrate between competing motivational demands. PVT neurons track the salience of both appetitive and aversive stimuli^33^ and regulate behavior when reward seeking conflicts with threat ^34–37^. The PVT integrates cortical and hypothalamic input and projects densely to limbic structures^38,39^ implicated in punishment resistance^10,23,25,40–48^. Moreover, the PVT is molecularly heterogeneous^49^ and expresses multiple neuropeptides that allow sustained and flexible modulation of downstream circuits across competing motivational states^34,50–54^. Among them, neurotensin (NT) released by anterior PVT (aPVT) neurons is shown to regulate neural processing of both positive and negative valence^52,53^. These findings led us to hypothesize that aPVT NT signaling regulates the behavioral impact of punishment during motivational conflict.

### Escalating punishment reorganizes reward seeking before mice disengage

To investigate how punishment resistance is regulated, we established a motivational conflict task in which reward seeking was paired with progressively increased footshock punishment at reward collection. Mice were trained to complete a fixed-ratio 3 (FR3) nosepoke requirement to obtain a 10 μL reward of 30% sucrose solution. During conflict sessions, entry into the sucrose delivery port triggered a 0.5-s footshock with a 0.2-s delay (**Fig. 1a, b**). Shock intensity started at 0.02 mA and increased 1.5-fold after every five sucrose collections (**Fig. 1c**). We quantified punishment resistance by the intensity mice tolerated to obtain sucrose as the shock breakpoint. Breakpoints did not differ significantly between males and females (**Fig. 1d**), and males (n = 93) and females (n = 58) collected fewer rewards during conflict than during training (**Extended Data Fig. 1a**). The ratio of rewards collected during training to those collected during conflict did not differ between sexes either (**Extended Data Fig. 1b**). The number of rewards collected during conflict did not correlate significantly with body weight expressed as a percentage of baseline (**Extended Data Fig. 1c**).

**FIGURE 1.**
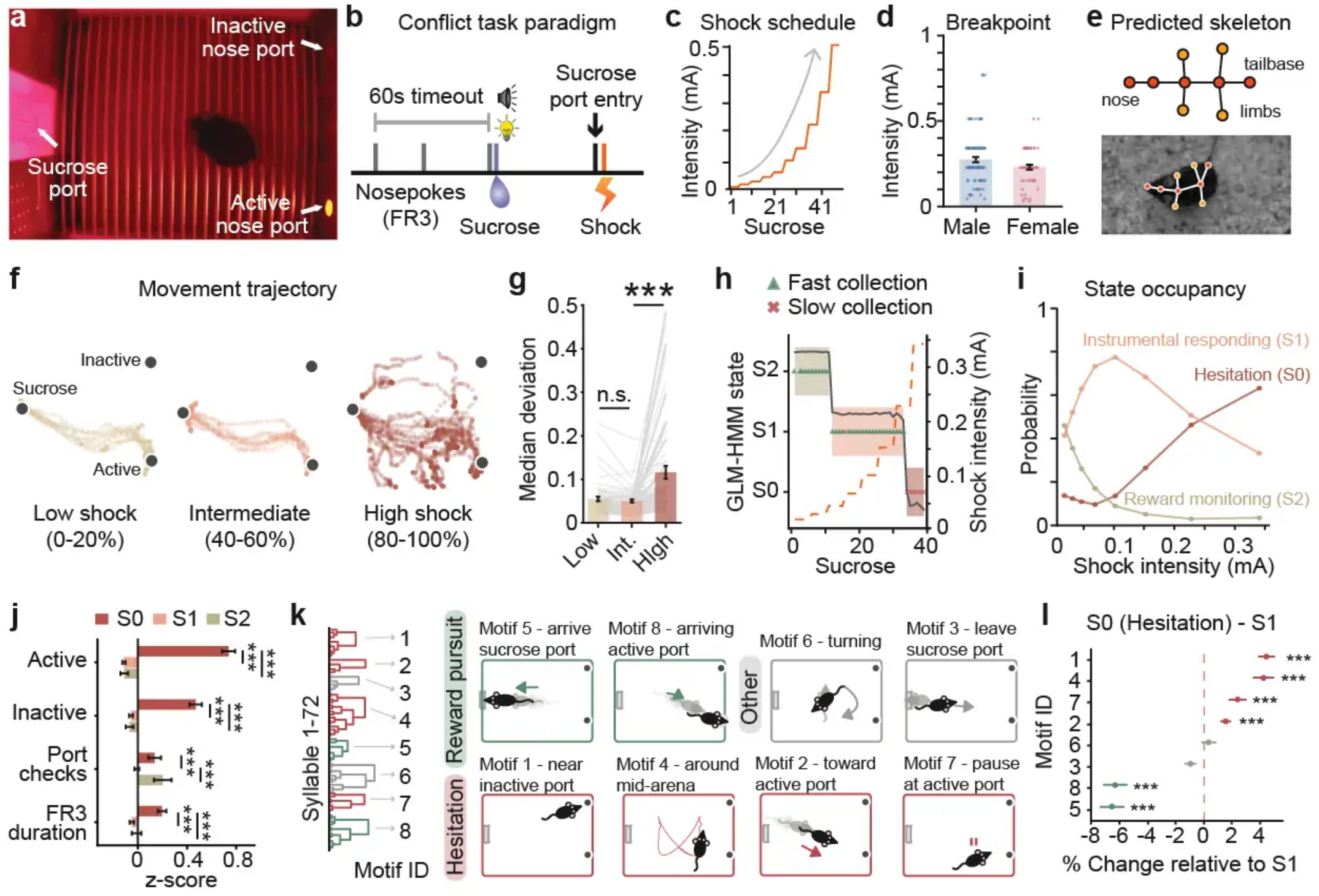
Punishment drives transitions between reward seeking and avoidance behavioral states. **a,b,** Motivational conflict task in which mice complete a fixed-ratio 3 (FR3) nosepoke requirement to obtain sucrose, followed by footshock delivered upon reward collection. Mice have 60 s to complete the FR3 requirement before counter resets. **c,** Footshock intensity progressively escalates with sucrose consumption, increasing 1.5-fold after every five sucrose deliveries, starting at 0.02 mA. **d,** Punishment breakpoint, defined as the highest intensity at which at least three rewards were earned in the conflict session. No sex-difference was observed. *Two-sided Mann-Whitney U test, U = 2403.5, p = 0.13.* **e,** DeepLabCut pose estimation of the nose, limbs and tailbase. **f,** Head trajectories from sucrose delivery to port entry in one example mouse: low trials (0-20% of max shock), intermediate (40-60%) and high (80-100%). **g,** Trajectory deviation from each mouse’s own low shock intensity-trial route, normalized to its start-to-port distance (n = 60 mice). *Two-sided Wilcoxon signed-rank tests: low vs intermediate, W = 775, p = 0.30; intermediate vs high, W = 191, ***p < 0.001.* **h,** Example session showing GLM-HMM state transitions among S0, S1 and S2 as shock intensity escalates. **i,** State occupancy as a function of shock intensity (S1, n = 6,200 trials; S0, n = 1,890; S2, n = 2,192). Occupancy shifts from sucrose port monitoring S2 to instrumental nosepoke-sucrose responding S1, then toward the hesitation-associated S0 at higher intensities. **j,** Three behavioral states exhibit distinct action profiles. S0 is characterized by elevated active and inactive nosepokes and prolonged FR3 completion time, whereas S1 and S2 exhibit similarly efficient instrumental responding but differ in intertrial reward-port checking. *One-way repeated-measures ANOVA with Holm-Šidák multiple comparison. ***p < 0.001.* **k,** Hierarchical clustering of 72 Keypoint-MoSeq movement syllables into eight behavioral motifs. **l,** Compared with the reward-approach state S1, avoidance-associated state S0 exhibits increased expression of hesitation-related motifs (1, 2, 4 and 7) and reduced expression of reward-pursuit motifs (5 and 8), revealing distinct behavioral organization associated with punishment-induced suppression of reward seeking. *One-way repeated-measures ANOVA with Bonferroni multiple comparison. ***p < 0.001*.

We first examined how mice approached the sucrose port after completing the nosepoke requirement that triggered sucrose delivery. We used DeepLabCut^55^ to track each mouse from sucrose delivery to sucrose port entry (**Fig. 1e,f**). At low and intermediate shock intensities, mice followed similar routes to the sucrose port. Trajectories deviated significantly more at high shock intensities (80-100% of each mouse’s maximum) than at intermediate intensities (40-60% of maximum) (**Fig. 1g**). To determine whether changes in reward collection were associated with changes in instrumental responding, we fitted a generalized linear model-hidden Markov model (GLM-HMM) to predict fast or slow collection from trial-by-trial behavioral measures^56^. A three-state model predicted held-out behavior better than one- or two-state models (**Fig. 1h** and **Extended Data Fig. 1d-f**). Early in the session, mice frequently checked the sucrose port between trials (state 2, S2). As mice became engaged in the task, efficient instrumental responding (S1) predominated. At higher shock intensities, mice increasingly occupied a state (S0) characterized by more active and inactive nosepokes, longer FR3 completion times and longer latencies to enter the sucrose port following reward delivery (**Fig. 1i, j**). Differences in nosepokes between S0 and S1 were also found within matched shock-intensity ranges (**Extended Data Fig. 1g**).

We next asked how mice moved during these states. We applied Keypoint-MoSeq^57^ to pose-tracking data and extracted 72 movement syllables, which were then grouped into eight motifs reflecting reward pursuit, hesitation and other movements (**Fig. 1k** and **Extended Data Fig. 1h**).

Compared with S1, S0 included more pauses at the active port and more movement near the inactive port and in the middle of the arena. Motifs associated with arrival at the active and sucrose ports were less frequent (**Fig. 1l**). Together, these findings suggest that escalating punishment progressively disrupts the organization of reward-seeking behavior, with increasing hesitation preceding the cessation of reward seeking.

### PVT^NT^ neurons dynamically encode aversive cues in an intensity- and experience-dependent manner

During the conflict task, both punishment intensity and cumulative exposure to punishment increase over previous trials. We therefore asked how the intensity of anticipated punishment and prior aversive experience can influence aPVT^NT^ responses to motivational valence. To examine responses to anticipated positive and negative valence independently of instrumental demands and sensory responses to outcomes themselves, we recorded aPVT^NT^ neurons during a Pavlovian discrimination task by combining in vivo Neuropixels recordings with optogenetic phototagging in freely moving *Nts*-Cre mice (**Fig. 2a** and **Extended Data Fig. 2a**). In the discrimination task, mice were trained to discriminate three distinct auditory tones predicting sucrose reward (10 μL, 30%), footshock (0.5 mA, 0.2 s) or no outcome (**Fig. 2b**). Following each recording session, we used 1-Hz photostimulation to identify ChR2-expressing aPVT^NT^ neurons (**Fig. 2c**).

**FIGURE 2.**
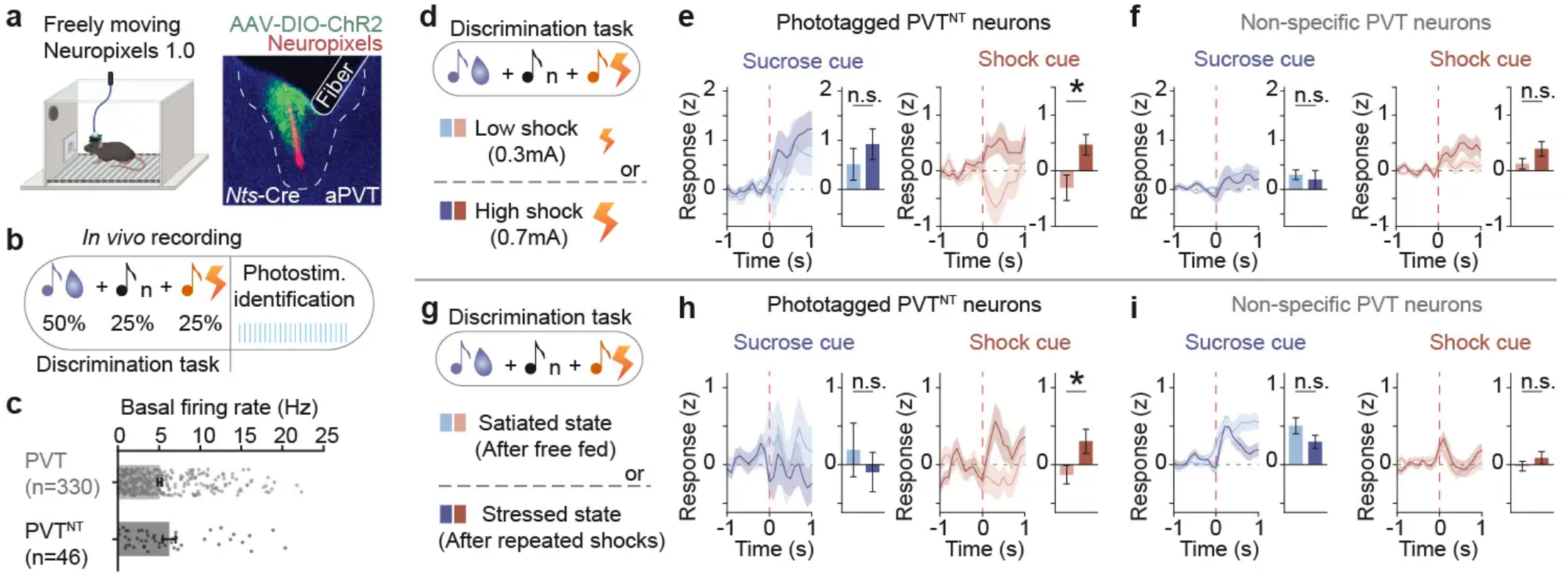
aPVT^NT^ neuron responses to shock-predictive cues scale with punishment intensity and internal state. **a,** Strategy for identifying PVT^NT^ neurons using optogenetic phototagging during freely moving Neuropixels recordings. **b,** A Pavlovian discrimination task in which auditory cues predicted sucrose reward (50%), a neutral outcome (25%) or footshock (25%). Photostimulation for neuron identification followed each session. **c,** Basal firing rates of phototagged aPVT^NT^ neurons and non-specific PVT neurons do not differ. *PVT, n = 330; PVT^NT^, n = 46; Two tailed t-test: t_374_ = 1.57, p= 0.12*. **d,** Experimental design for assessing neural sensitivity to predicted punishment intensity using cues associated with low-intensity (0.3 mA) or high-intensity (0.7 mA) footshock. **e,f,** Phototagged PVT^NT^ neurons exhibit significantly greater responses to cues predicting high-intensity shock, without significant changes in sucrose-cue responses (***e****; 0.3 mA, n = 11; 0.7 mA, n = 16; sucrose cue, t_25_ = 0.89, p = 0.38; shock cue, t_25_ = 2.63, *p = 0.014*). This intensity-dependent modulation is absent in non-specific PVT neurons (***f****; 0.3 mA, n = 125; 0.7 mA, n = 42; sucrose cue, t_165_ = 0.47, p = 0.64; shock cue, t_165_ = 1.50, p = 0.14*). **g,** Experimental design for assessing the effects of internal state on cue-evoked activity by comparing responses following free feeding (satiated state) or repeated shock exposure (stressed state). **h,i,** Repeated shock exposure selectively enhances shock-cue responses in phototagged aPVT^NT^ neurons without significantly altering sucrose-cue responses (***h****; satiated, n = 17 neurons; stressed, n = 19; sucrose cue, t_34_ = 0.46, p = 0.65; shock cue, t_34_ = 2.11, *p = 0.042*). Non-specific PVT neurons show no significant modulation of either cue response (***i****; satiated, n = 119; stressed, n = 82; sucrose cue, t_199_ = 1.46, p = 0.14; shock cue, t_199_ = 1.05, p = 0.30*).

We first characterized aPVT^NT^ responses to cues predictive of positive and negative valence. Consistent with the functional heterogeneity of aPVT neurons in valence encoding^58^, hierarchical clustering revealed six cue-response profiles (**Extended Data Fig. 2b,c**). Phototagged aPVT^NT^ neurons were selectively enriched in a cluster that responded to both shock-predictive and neutral cues but showed little response to the sucrose-predictive cue (**Extended Data Fig. 2d**), suggesting that aPVT^NT^ neurons preferentially encode cues associated with non-rewarding outcomes.

To determine whether aPVT^NT^ responses to predictive cues reflected the intensity of anticipated punishment, we varied the intensity of footshock associated with the cue (0.3 or 0.7 mA) (**Fig. 2d**). aPVT^NT^ neurons exhibited significantly greater responses to the cue predicting higher-intensity footshock, whereas responses to the sucrose-predictive cue did not differ significantly between conditions (**Fig. 2e**). In non-phototagged aPVT neurons, responses to neither cue differed significantly between conditions (**Fig. 2f**).

We next asked whether prior aversive experience influenced aPVT^NT^ responses to predictive cues. In a separate experiment, we compared cue responses following free feeding or repeated footshock exposure (**Fig. 2g**). aPVT^NT^ neurons exhibited significantly greater responses to the shock-predictive cue following repeated footshock exposure than following free feeding, whereas responses to the sucrose-predictive cue did not differ between conditions (**Fig. 2h**). Neither cue response differed between conditions in non-phototagged neurons (**Fig. 2i**). We further found that cue identity can be decoded from all aPVT neurons in both conditions, but removing phototagged aPVT^NT^ neurons impaired decoding more than removing an equal number of randomly selected neurons only following repeated footshock exposure (**Extended Data Fig. 2e-g**), suggesting a greater contribution of aPVT^NT^ neurons to population coding of predicted outcomes following aversive experience.

Together, these findings indicate that aPVT^NT^ responses to aversive cues depend on both the intensity of the predicted outcome and prior aversive experience. Previous work established that PVT neurons dynamically track the motivational salience of appetitive and aversive stimuli^33^. Our findings extend this framework by identifying aPVT^NT^ neurons as a molecularly defined population that preferentially encodes aversive salience.

### aPVT^NT^-CeA NT projection promotes punishment resistance

We next asked how aPVT^NT^ activity regulates reward seeking under punishment during the conflict task. We first compared PVT projections that have been implicated in reward and punishment, including projections to the central amygdala (CeA)^10,40–43^, nucleus accumbens (NAc)^19,45,59–62^, and bed nucleus of the stria terminalis (BNST)^63,64^. We expressed Cre-dependent ChR2 or a control fluorophore in the aPVT of *Nts*-Cre mice and stimulated axon terminals in each target in separate cohorts of both sexes (**Fig. 3a**). To distinguish the effects on instrumental reward seeking and punishment processing, we delivered stimulation either during nosepokes or overlapping with footshock delivery in separate sessions (**Fig. 3a**). We found that activation of the aPVT^NT^-CeA projection during footshock, but not during nosepokes, increased the shock breakpoint (**Fig. 3b**). Activation of aPVT^NT^ projections to the NAc or BNST did not alter shock breakpoint during either stimulation period (**Fig. 3c, d**). In addition, we observed no significant sex-dependent differences in the effects of any projection-specific activation on shock breakpoint during the task (**Extended Data Fig. 3a-l**).

**FIGURE 3.**
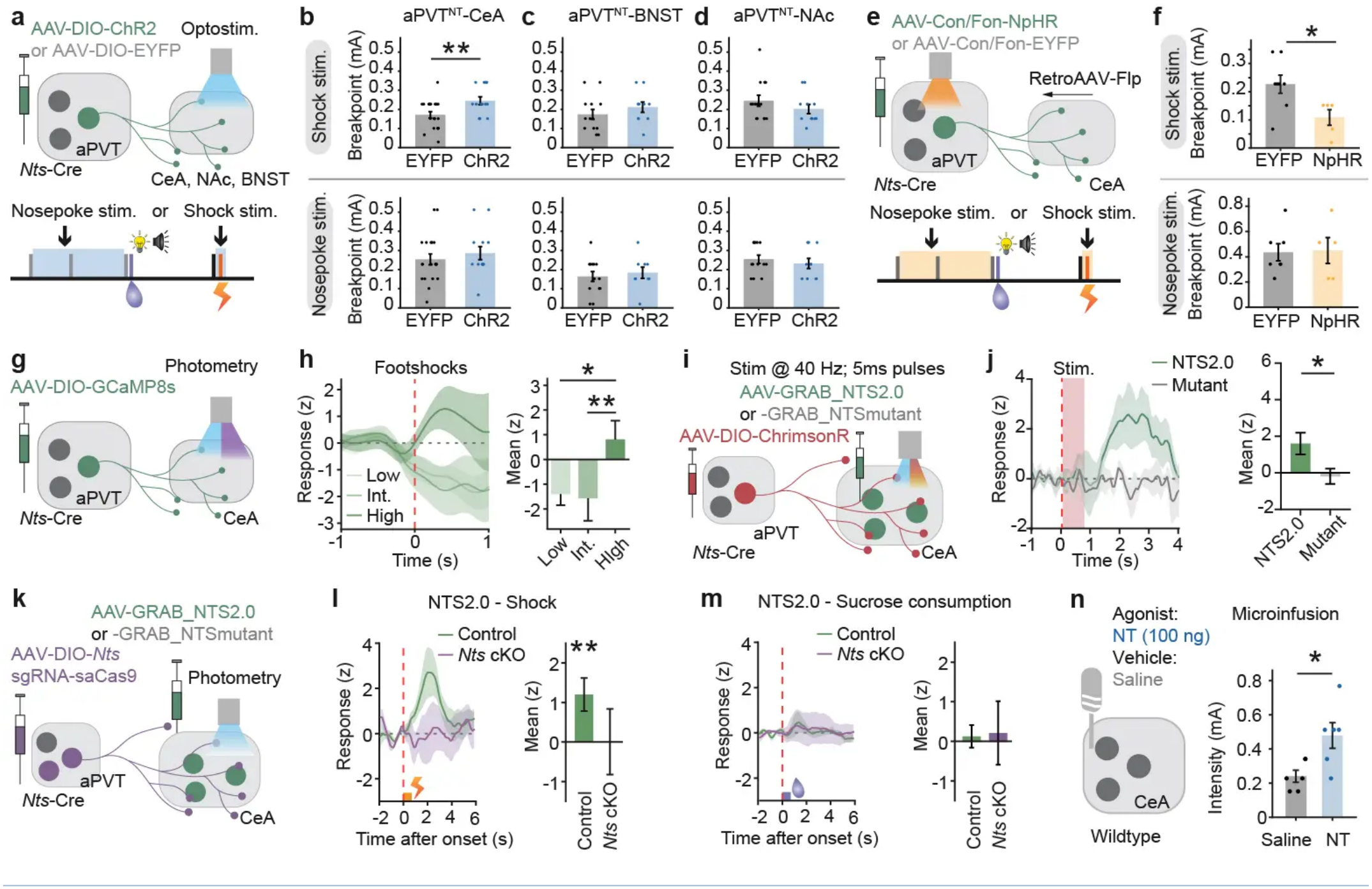
aPVT^NT^-CeA NT signaling promotes punishment-resistant reward seeking. **a,** Experimental strategy for projection-specific optogenetic activation of aPVT^NT^ terminals in the central amygdala (CeA), nucleus accumbens (NAc), or bed nucleus of the stria terminalis (BNST) during nosepokes or footshock delivery in the motivational conflict task. **b,** Optogenetic activation of aPVT^NT^-CeA projections during footshock delivery significantly increases punishment resistance (upper), whereas activation during nosepokes has no significant effect (lower). *Two-tailed Welch’s t-test. EYFP n = 20, ChR2 n = 13; Nosepoke stim: t_(25.8)_ = 0.73, p = 0.472; Shock stim: t_(26.1)_ = 2.80, **p = 0.010;* **c,d,** Activation of aPVT^NT^-NAc or aPVT^NT^-BNST projections does not significantly alter punishment resistance during either stimulation period. *Two-tailed Welch’s t-test. aPVT^NT^-BNST: EYFP n = 13, ChR2 n = 9-10; aPVT^NT^-NAc: EYFP n = 13-14, ChR2 n = 10-11. Nosepoke stim: aPVT^NT^-BNST: t_(18.1)_ = 0.51, p = 0.617; aPVT^NT^-NAc: t_(18.9)_ = 0.66, p = 0.516. Shock stim: aPVT^NT^-BNST: t_(20.3)_ = 1.01, p = 0.326; aPVT_NT_-NAc: t_(23.0)_ = 1.16, p = 0.259.* **e,** Intersectional viral strategy for selective optogenetic inhibition of CeA-projecting aPVT^NT^ neurons using retrograde Flp recombinase and Cre- and Flp-dependent NpHR expression. **f,** Optogenetic inhibition of aPVT^NT^-CeA neurons during footshock delivery significantly reduces punishment resistance (upper), whereas inhibition during nosepokes has no significant effect (lower). *Two-tailed Welch’s t-test. EYFP n = 7-8, NpHR n = 5; Nosepoke stim: t_(7.3)_ = 0.12, p = 0.908; Shock stim: t_(10.8)_ = 2.80, *p = 0.018.* **g,** Experimental strategy for monitoring aPVT^NT^-CeA axonal calcium activity during the conflict task using fiber photometry. **h,** aPVT^NT^-CeA projections exhibit punishment-intensity-dependent responses to footshock, shifting from suppression at low and intermediate intensities to activation at high intensities. *n = 9, one-way repeated-measures ANOVA: F_(2,16)_ = 7.50, **p = 0.005; Tukey’s post hoc: low vs high, *p = 0.014; intermediate vs high, **p = 0.008; low vs intermediate, p = 0.966.* **i,** Experimental strategy for detecting NT release in the CeA using the genetically encoded GRAB-NTS2.0 sensor or its mutant control during optogenetic activation of aPVT^NT^ terminals. **j,** Optogenetic activation of aPVT^NT^ terminals evokes robust NT sensor responses in the CeA, which are absent in the mutant sensor control, demonstrating NT release from aPVT^NT^ projections. *Two-tailed Welch’s t-test. NTS2.0 n = 7, Mutant n = 5; t_(9.8)_ = 2.48, *p = 0.033.* **k,** Experimental strategy combining GRAB-NTS photometry with CRISPR-mediated *Nts* deletion in aPVT^NT^ neurons to determine their contribution to shock-evoked NT release in the CeA. **l,** Footshock evokes robust NT sensor responses in the CeA, which are absent in mice with *Nts* deletion in aPVT^NT^ neurons. *One-sample exact permutation test against zero, NTS2.0 n = 10: **p = 0.006; CRISPR n = 4: p = 1.00.* **m,** Sucrose consumption did not evoke CeA NT sensor responses in both control and aPVT *Nts* cKO mice. *One-sample exact permutation test against zero, NTS2.0 n = 7: p = 0.645; CRISPR n = 4: p = 0.799.* **n,** Local NT infusion into the CeA significantly increases punishment resistance compared with vehicle infusion. *Two-tailed Welch’s t-test. Vehicle n = 6, NT n = 6; t_(7.1)_ = 2.88, *p = 0.023*.

To test whether endogenous activity in CeA-projecting aPVT^NT^ neurons promotes punishment resistance, we combined retrograde Flp expression from the CeA with Cre- and Flp-dependent halorhodopsin (NpHR) expression in the aPVT and inhibited the cell bodies of these neurons (**Fig. 3e**). We found that inhibition during footshock lowered the breakpoint and reduced the number of active nosepokes, while inhibition during nosepokes had no effects (**Fig. 3f** and **Extended Data Fig. 3n, o**). In addition, aPVT^NT^-CeA activation shortened the duration of shock-induced flinching, whereas inhibition of CeA-projecting neurons prolonged it (**Extended Data Fig. 4a**). Neither manipulation changed place preference scores or distance traveled relative to controls in a real-time place preference test (**Extended Data Fig. 4**).

We next recorded calcium activity in aPVT^NT^ axons in the CeA during conflict using GCaMP8s and fiber photometry (**Fig. 3g**). We found that footshock-induced responses scaled with shock intensity, shifting from inhibition at low and intermediate intensities to activation at high intensities (**Fig. 3h** and **Extended Data Fig. 5c**). Responses to nosepokes were not different across shock intensities (**Extended Data Fig. 5d**). These findings demonstrate that aPVT^NT^-CeA projection promote reward-seeking under punishment and are strongly recruited when punishment was most severe.

Because aPVT^NT^ neurons can release both glutamate and NT^53^, we asked whether punishment evokes NT release in the CeA. We first monitored the genetically encoded NT sensor GRAB-NTS2.0^65^ or its nonresponsive mutant in the CeA while stimulating aPVT^NT^ terminals expressing red-light shifted excitatory opsin ChrimsonR. We found that terminal stimulation elicited a larger response from the NT sensor than from the mutant (**Fig. 3i,j**), indicating the sensitivity and specificity of the NT sensor in vivo.

To identify the source of NT released during motivational conflict, we combined CeA sensor recordings with CRISPR-mediated conditional deletion of *Nts* in aPVT^NT^ neurons (**Fig. 3k**). We observed that footshock elicited a robust increase in NT sensor activity in controls, which was absent in mice treated with *Nts* deletion in aPVT neurons (**Fig. 3l**). In a separate experiment, we recorded NT sensor activity during nosepoke-sucrose training without footshock punishment and observed minimal NT sensor responses to sucrose consumption in both control and cKO mice (**Fig. 3m**). As a control, we did not observe significant mutant sensor responses to either footshock or sucrose consumption (**Extended Data Fig. 5h,i**). In addition, nosepoke-induced NT signals were unaffected by *Nts* deletion during the conflict task (**Extended Data Fig. 5j**). These findings indicate the aPVT as a source of shock-induced NT release in the CeA.

We then asked how NT signaling in the CeA affects punishment resistance. Consistent with optogenetic manipulation and NT sensor recordings, local infusion of NT increased the shock breakpoint relative to saline (**Fig. 3n** and **Extended Data Fig. 5e**). In contrast, pharmacological blockade of NTSR1 or CeA Ntsr1 deletion decreased shock breakpoint compared to its vehicle infusion or the scramble guide controls (**Extended Data Fig. 5f, g**). Together, these results support a model in which punishment recruits thalamic NT release and NTSR1 signaling in the CeA to promote punishment resistance.

### CeA NTSR1 signaling attenuates the representation of shock during conflict

Extensive studies have revealed that distinct CeA populations encode positive and negative valence^41,66–70^. NT could therefore promote punishment resistance by enhancing CeA neural representation of reward, attenuating that of punishment or both. To distinguish these possibilities, we used a head-mounted miniature microscope to image individual CeA neurons expressing GCaMP8f under a pan-neuronal promoter in *Ntsr1*-Cre mice. We recorded from the hemisphere in which we had either deleted *Ntsr1* in the CeA or expressed a control guide RNA (**Fig. 4a** and **Extended Data Fig. 6b**). To dissociate neural representations of reward and punishment from those of conflicting outcomes, we interleaved Reward-only and Shock-only probe trials at each shock intensity with Reward-Shock conflict trials in a 1:1:3 ratio, (**Fig. 4b**).

**FIGURE 4.**
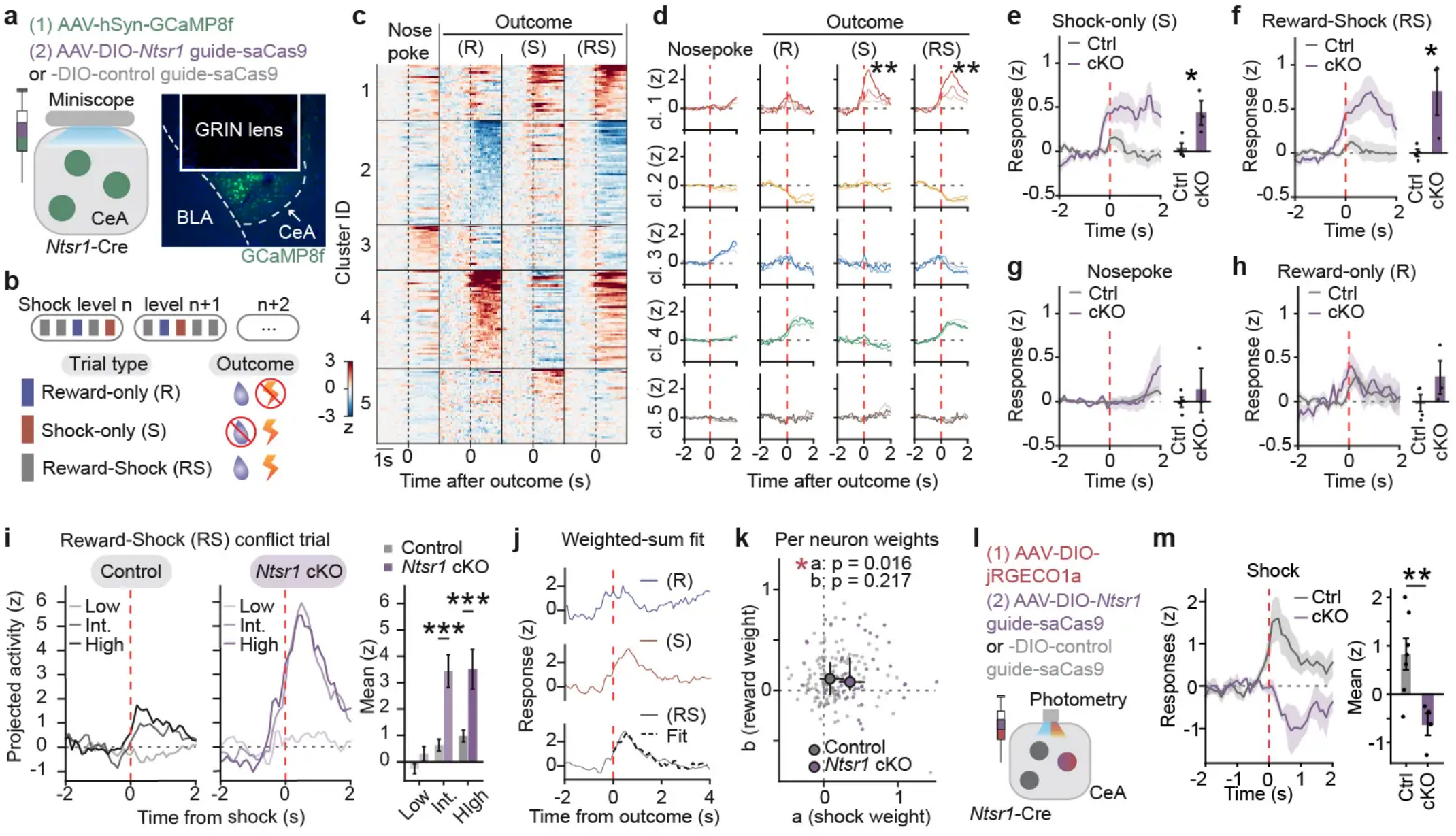
*Ntsr1* deletion in the CeA biases neural representations of conflicting outcomes towards punishment. **a,** Schematic of single-cell calcium imaging in the CeA of *Ntsr1*-Cre mice following viral expression of GCaMP8f and ipsilateral Cre-dependent CRISPR-saCas9-mediated deletion of *Ntsr1* (*Ntsr1* cKO) or a control guide RNA. Representative histological image showing GCaMP8f expression and GRIN lens placement. **b,** Schematic of the punished reward-seeking task incorporating reward-only (R) and shock-only (S) probe trials interspersed with reward-shock (RS) conflict trials across escalating shock intensities. **c,** Heat maps of normalized activity of individual CeA neurons aligned to nosepoke and outcome onset across the three trial types, grouped into five functional clusters (control 141 neurons, 4 mice; cKO 51 neurons, 3 mice). The clusters are shock-excited (1), reward-suppressed (2), nosepoke-ramping (3), reward-excited (4) and non-responsive (5). **d,** Shock-excited cluster 1 responses grow as shock intensity increased. Mean activity of neurons in each functional cluster in control and *Ntsr1* cKO mice for low, intermediate and high shock intensity trials (pale to dark). Repeated-measures one-way ANOVA across intensity on 0-2 s responses, *Holm-corrected over 20 cluster x event tests. Cluster 1 S, F_(2,54)_ = 8.88, **p = 0.009. Cluster 1 RS, F_(2,54)_ = 9.44, **p = 0.006. All other tests Holm p > 0.06.* **e-h,** *Ntsr1* cKO neurons respond more strongly to shock-containing outcomes, but not to nosepoke or sucrose consumption. *Linear mixed model on 0-2 s responses with mouse as random intercept: nosepoke p = 0.592, reward-only p = 0.742, shock-only **p = 0.004, Reward-Shock *p = 0.03. Dots are per mouse.* **i,** Population shock-intensity coding is greater in *Ntsr1* cKO during RS trials, compared to controls. *Two-way ANOVA (treatment x intensity) with Šídák-corrected comparisons. Treatment F_(1,165)_ = 40.66, ***p < 0.001; intensity F_(2,165)_ = 20.79, ***p < 0.001; interaction F_(2,165)_ = 6.45, **p = 0.002. cKO vs control: low p = 0.238, intermediate ***p < 0.001, high ***p < 0.001.* **j,** Representative reconstruction of the neural response to the reward-shock conflict outcome as a weighted linear sum of responses to shock-only and reward-only outcomes RS(t) = a·S(t) + b·R(t) + c. For this representative neuron, Shock weight (a) = 1.08, Reward weight (b) = -0.07, R² = 0.93. **k,** Distribution of fitted shock (a) and reward (b) weights for individual CeA neurons in control and *Ntsr1* cKO mice. *Ntsr1* cKO neurons carry a larger shock weight in their RS responses, with no change in the reward weight, suggesting that *Ntsr1* deletion amplifies the punishment component of the conflict response. *Linear mixed model (LMM) with mouse as random intercept. Shock weight a, *p = 0.016. Reward weight b, p = 0.217.* **l,** Schematic of fiber photometry calcium recording of CeA^NTSR1^ neurons. **m,** *Ntsr1* cKO abolishes CeA^NTSR1^ responses to footshock during the conflict task. *Control, n = 7 mice; cKO, n = 4 mice; Welch’s t-test, t_(8.7)_ = 3.67, **p = 0.005*.

Using k-means clustering of principal component scores, we classified all CeA neurons across control and cKO mice by their activity around nosepokes and outcomes (**Fig. 4c** and **Extended Data Fig. 6c**), and identified five clusters, characterized by shock excitation, reward suppression, nosepoke-associated ramping, reward excitation and minimal event-related responses, respectively. We found that only the shock-excited cluster showed significant modulation by shock intensity on both Shock-only and

Reward-Shock trials (**Fig. 4d**). The proportion of neurons assigned to this cluster was also significantly greater in *Ntsr1* cKO mice than in control mice (**Extended Data Fig. 6d**). Consistent with this finding, we found that population mean responses to Shock-only and Reward-Shock outcomes were larger in cKO mice than in controls (**Fig. 4e, f**), whereas CeA responses to nosepokes and Reward-only outcomes did not differ between groups (**Fig. 4g, h**).

To quantify how strongly the population response reflected shock intensity, we defined a shock-intensity axis for each mouse using the slopes of individual neurons’ responses across Shock-only intensity levels^71,72^ (**Extended Data Fig. 6e, f**). We then projected responses from each trial type onto this axis. On Reward-Shock trials, projected activity was greater in cKO mice than in controls at intermediate and high intensities (**Fig. 4i**), a similar effect found on Shock-only trials (**Extended Data Fig. 6i**). By contrast, we observed no significant differences on Reward-only trials (**Extended Data Fig. 6j**). These findings suggest that CeA population activity carries a graded representation of shock responses when presented alone and with reward, and that *Ntsr1* deletion amplifies this representation.

We next asked whether *Ntsr1* deletion altered the relative contributions of reward and shock to CeA population activity during Reward-Shock trials. We visualized population activity to conflicting outcomes along orthogonal shock and reward axes (**Extended Data Fig. 6g**). Cosine similarity analysis revealed that *Ntsr1* deletion shifted the Reward-Shock response toward the Shock-only response and away from the Reward-only response (**Extended Data Fig. 6h**). To distinguish whether this shift reflected an increased contribution of shock or a decreased contribution of reward, we modeled each neuron’s Reward-Shock response as a weighted sum of its Shock-only and Reward-only responses^73,74^ (**Fig. 4j**). The fitted shock weight was greater in cKO mice than in controls, whereas the reward weight did not differ between groups (**Fig. 4k**), suggesting that the shift toward shock representation was driven by an increased weighting of shock rather than a reduced weighting of reward. These findings indicate that loss of CeA NTSR1 signaling strengthened the contribution of shock to the neural response of combined outcomes.

We next investigate how NTSR1 signaling regulates responses specifically in NTSR1-expressing CeA (CeA^NTSR1^) neurons during the conflict task. We expressed Cre-dependent jRGECO1a in CeA^NTSR1^ neurons and recorded their activity by fiber photometry after ipsilateral *Ntsr1* deletion or expression of a control guide RNA (**Fig. 4l** and **Extended Data Fig. 6k**). In this population, *Ntsr1* deletion attenuated the response to footshock (**Fig. 4m**), opposite to its effect in the broader CeA population. Responses to sucrose consumption and nosepokes did not differ significantly between groups (**Extended Data Fig. 6l, m**). Given that NT activate lateral CeA (CeL) neurons and enhance inhibitory transmission onto medial CeA (CeM) neurons^75^, this opposing effect of *Ntsr1* deletion on different CeA populations suggest that NTSR1 signaling may recruit CeA^NTSR1^ neurons to inhibit other CeA neurons in response to footshock during the conflict task.

### CeA NTSR1 signaling has opposing effects on passive and active defensive behavior

We next asked whether CeA NTSR1 signaling simply reduces overall aversive sensitivity or has different effects on passive and active defensive responses to threat. To examine defensive behaviors independently of reward seeking, we tested mice in a Pavlovian fear-conditioning task (**Fig. 5a**). We found that mice with bilateral CeA *Ntsr1* deletion showed reduced conditioned freezing during shock-predictive tones and exhibited greater peak acceleration during darting in the intertrial interval (ITI) than controls (**Fig. 5b, c**), as well as enhanced movement speed to footshock itself (**Extended Data Fig. 7a**). Across mice, peak acceleration during ITI darting correlated negatively with cue-induced freezing (**Fig. 5d**), suggesting that CeA *Ntsr1* deletion shifts the balance of defensive behavior toward more vigorous active responses and away from passive responses. These findings led us to ask whether CeA NTSR1 signaling differentially regulates neural responses to anticipated threat and to the aversive outcome itself. We recorded CeA activity with Neuropixels probes in control mice and mice with CeA Ntsr1 deletion during a Pavlovian discrimination task in which two auditory tones predicted sucrose or footshock (**Fig. 5e-g** and **Extended Data Fig. 7b**). Compared with controls, mice with CeA Ntsr1 deletion showed a reduced population response to the shock-predictive cue, with a smaller proportion of neurons excited by the cue (**Fig. 5h** and **Extended Data Fig. 7c**). By contrast, Ntsr1 deletion enhanced the response to footshock itself (**Fig.5i** and **Extended Data Fig. 7d**), consistent with the enhanced shock response observed during the conflict task (**Fig. 4e, f**). Responses to the sucrose-predictive cue did not differ between groups (**Fig. 5j** and **Extended Data Fig. 7e**).

**FIGURE 5.**
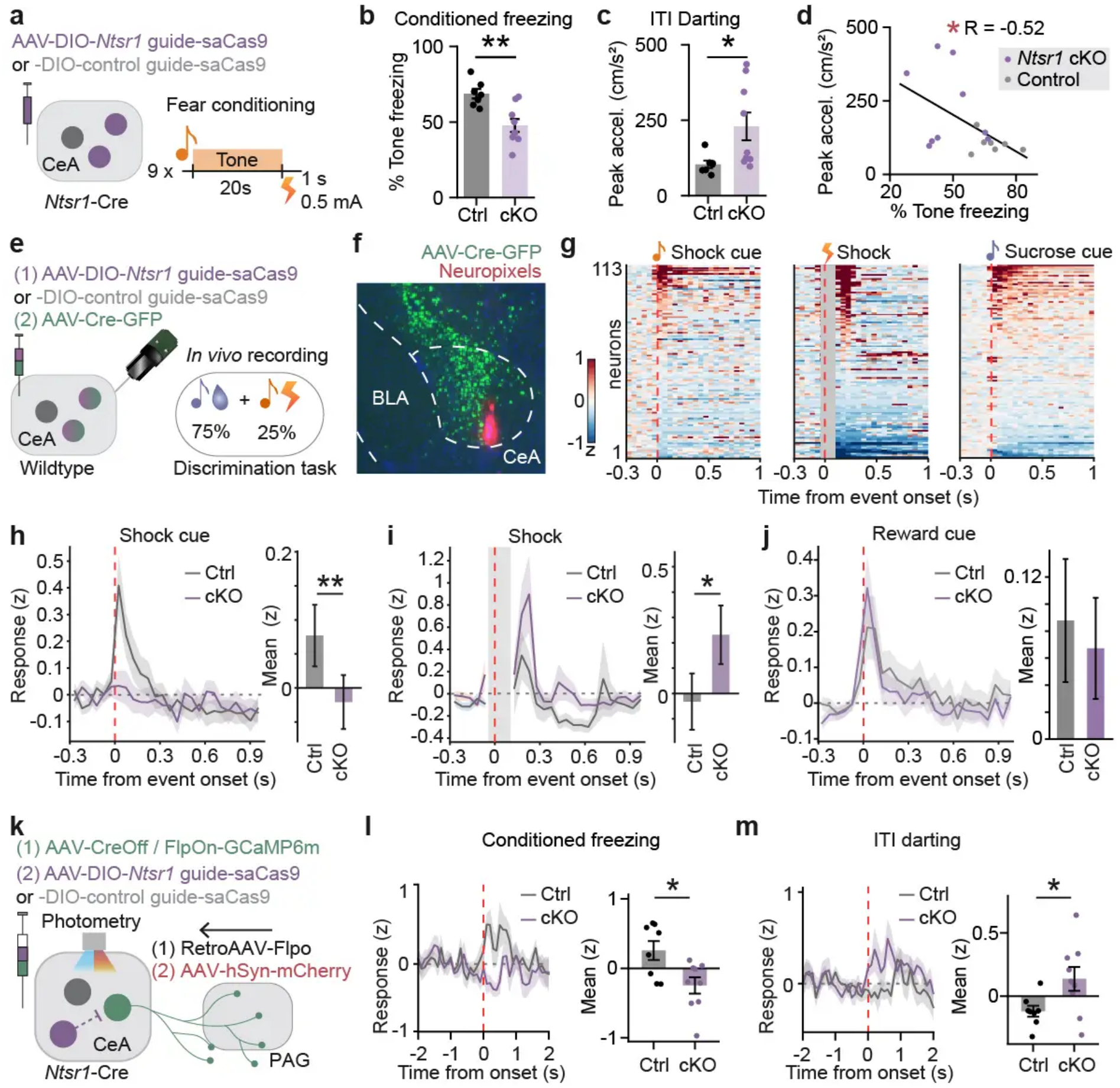
CeA NTSR1 signaling constrains active defensive responses. **a,** Viral strategy for bilateral deletion of *Ntsr1* in CeA^NTSR1^ neurons and the Pavlovian fear conditioning paradigm, consisting of nine presentations of a 20 s auditory tone followed by a 1 s, 0.5 mA footshock. **b,** Bilateral *Ntsr1* deletion in CeA^NTSR1^ neurons reduces cue-evoked freezing. *Control n = 7, cKO n = 9 mice. Unpaired two-tailed t-test; t_(14)_ = 3.76, **p = 0.0021.* **c,** Bilateral *Ntsr1* deletion enhances darting acceleration during intertrial interval (ITI). *Unpaired two-tailed t-tests, t_(14)_ = 2.34, *p = 0.035.* **d,** Darting acceleration is negatively correlated with tone-induced freezing across control and *Ntsr1* cKO mice. *Pearson r = -0.52, *p = 0.039.* **e,** Schematic of the viral strategy for ipsilateral CRISPR-mediated deletion of *Ntsr1* in the CeA combined with in vivo Neuropixels recordings in wild-type mice during a Pavlovian discrimination task. **f,** Representative histological image showing viral expression (green) and the Neuropixels probe track (red) in the CeA. **g,** Heatmaps of z-scored neuronal responses aligned to the onset of shock-predictive cues (lef), footshock (mid), and sucrose-predictive cues (right). Each row represents an individual neuron. Gray shading in shock responses indicates the duration of electrical artifact induced by footshock delivery. Control n = 52 neurons (5 mice); cKO n = 61 neurons (4 mice). **h,** *Ntsr1* deletion attenuates CeA neural responses to shock-predictive cues *Two-sided Mann-Whitney. U = 2076.5, *p = 0.027.* **i,** *Ntsr1* deletion enhances CeA neural responses to footshock. Gray shading indicates the duration of electrical artifact induced by footshock delivery. *Two-sided Mann-Whitney, U = 1314, *p = 0.044.* **j,** *Ntsr1* deletion did not affect CeA neural responses to sucrose-predictive cues. *Two-sided Mann-Whitney. U = 1542, p = 0.8021* **k,** Intersectional viral strategy for fiber photometry recordings from NTSR1-negative, PAG-projecting CeA neurons combined with ipsilateral CRISPR-mediated deletion of *Ntsr1* in CeA^NTSR1^ neurons. **l,m,** *Ntsr1* deletion significantly reduces the activity of NTSR1-negative, PAG-projecting CeA neurons during tone-induced freezing and enhances their activity during ITI darting. *Control n = 8 and cKO n = 9 mice. Welch’s t-test: tone freezing, t_(14.3)_ = 2.79, *p = 0.014; ITI darting, t_(11.1)_ = 2.47, *p = 0.031*.

A remaining question is how CeA^NTSR1^ neurons are integrated into the established CeA circuits that organize defensive behavior. It is known that CeA inhibitory microcircuits involving molecularly defined CeL neurons regulate CeM output to downstream structures, including the periaqueductal gray (PAG)^76–82^. Although we and others found that *Ntsr1* expression was concentrated in the CeL (**Extended Data Fig. 7f**)^83,84^, it showed limited overlap with markers of previously characterized CeL populations, including *Prkcd*, *Sst* and *Crh*^85^ (**Extended Data Fig. 7g**). Cell type-specific tracing further revealed that the projection profile of CeA^NTSR1^ neurons was biased toward anterior structures relative to that of the pan-neuronal CeA, with a smaller proportion of projection labeling in the PAG (**Extended Data Fig. 7h-l**). These findings suggest that NTSR1 signaling may influence PAG-projecting CeA neurons indirectly.

We therefore asked whether and how NTSR1 signaling in CeA^NTSR1^ neurons regulates the activity of NTSR1-negative, PAG-projecting CeA neurons during defensive behavior. To selectively target these neurons, we injected a retrograde AAV expressing Flp into the PAG and a Cre-OFF and Flp-ON AAV expressing GCaMP6m into the CeA of *Ntsr1*-Cre mice (**Extended Data Fig. 7m, n**). We then recorded calcium activity from these neurons using fiber photometry during fear conditioning, following ipsilateral CRISPR-mediated deletion of *Ntsr1* in CeA^NTSR1^ neurons (**Fig. 5k**). We found that *Ntsr1* deletion reduced the activity of NTSR1-negative, PAG-projecting CeA neurons during cue-induced freezing but increased their activity during ITI darting (**Fig. 5l, m**), without altering defensive behaviors (**Extended Data Fig. 7o**). These findings indicate that CeA NTSR1 signaling promotes the recruitment of PAG-projecting CeA neurons during freezing while limiting their recruitment during darting, potentially through local inhibitory microcircuits.

## Discussion

Previous studies have identified neural pathways through which aversive outcomes suppress ongoing reward seeking^25,59,86–89^. Our findings reveal a complementary mechanism through which punishment limits its own suppressive effect on behavior. As punishment intensified, mice became increasingly hesitant to collect sucrose, yet footshock more strongly recruited aPVT^NT^ terminals in the CeA. Optogenetic activating aPVT^NT^-CeA projection during footshock increased the maximum shock intensity mice tolerated to obtain sucrose, whereas inhibiting this projection lowered it.

Footshock evoked NT release in the CeA, where NTSR1 signaling promoted punishment resistance by attenuating the neural representation of punishment during motivational conflict. Furthermore, CeA NTSR1 signaling favored passive defense while constraining the vigor of active defensive responses and differentially regulated the recruitment of PAG-projecting CeA neurons during these behaviors. Together, these findings identify a thalamic neuropeptidergic pathway that is recruited by punishment and promotes behavioral persistence despite it.

Our findings suggest a division of computational roles between the thalamus and amygdala in transforming punishment salience into behavioral responses. Previous work linked dynamic salience coding in the PVT to associative learning and showed that aPVT NT regulates valence assignment and social valence in the basolateral amygdala and ventral hippocampus, respectively^33,52,53^. Here, aPVT^NT^ neurons encoded the intensity of anticipated punishment, whereas NTSR1 signaling in the CeA reduced the contribution of punishment to the neural representation of conflicting outcomes. Thus, a neural signal that grows with punishment can engage a mechanism that limits how strongly that outcome is represented downstream.

How might NTSR1 signaling attenuate punishment encoding in the CeA? We found that deletion of Ntsr1 diminished shock responses in CeA^NTSR1^ neurons while enhancing responses across the broader CeA population. Given that NT enhances inhibitory transmission onto CeM neurons^75^, these opposing effects suggest that NT may recruit CeA^NTSR1^ neurons to constrain punishment-related activity in other CeA neurons through local inhibitory microcircuits. Such a mechanism could allow a relatively small population of neuropeptide-responsive neurons to regulate how strongly punishment is represented across the CeA.

A striking observation is that loss of CeA NTSR1 signaling reduced both punishment resistance and conditioned freezing. This apparent paradox may be explained by the distinct ways in which defensive behaviors interfere with ongoing actions. While freezing temporarily arrests ongoing actions, the suppression of instrumental behavior can dissociate from freezing^36,90,91^. Active defensive responses, in turn, can redirect behavior away from reward pursuit and toward escape or avoidance^1,92^. During fear conditioning, reduced freezing following Ntsr1 deletion was associated by more vigorous darting. Ntsr1 deletion also reduced the activity of PAG-projecting CeA neurons during freezing while enhancing their activity during darting. By constraining active defensive responses, CeA NTSR1 signaling may promote punishment resistance by limiting the extent to which adverse outcomes redirect behavior away from reward pursuit.

The relatively slow actions of neuropeptidergic signaling could extend their influence beyond the immediate response to punishment. Repeated recruitment of this pathway could further promote experience-dependent plasticity that produces lasting changes in punishment resistance. A mechanism that ordinarily sustains adaptive goal pursuit in the face of adversity may thereby contribute to the persistence of harmful behaviors in psychiatric disorders.

## Methods

### Animals and housing

Adult *Nts*-Cre, *Ntsr1*-Cre, and C57BL/6J wild type mice, at least 2 months of age, were used for all experiments. Wild type mice were purchased from Jackson Laboratory. Cre mice were bred at the Northwestern University animal facility under protocols approved by the Center for Comparative Medicine. Mice were housed with randomly assigned littermates in groups of three or four per cage and maintained on a 12-h reverse light/dark cycle, with food and water available *ad libitum*, except when otherwise indicated in the experimental procedures. Under food-restriction conditions, mice were maintained at 85% of their baseline body weight. During experimental procedures, female mice received 1.5-2 g of chow per mouse per day, whereas male mice received 2-2.5 g of chow per mouse per day. Food restriction was maintained for no longer than 20 days.

### Stereotaxic surgeries

Both male and female mice were used in all experiments. All surgical procedures were performed under aseptic conditions using a digital stereotaxic instrument (RWD, model 68803). Mice were anesthetized with isoflurane (3% for induction and 1.5-2% during surgery), and body temperature was maintained using a heating pad. Ketoprofen (10 mg/kg, subcutaneous) was administered immediately before surgery and again the following day. Topical lidocaine (1%) was applied to the scalp before making the incision. For all viral injections, glass micropipettes (RWD; GC-3.5, OD: 1.14 mm, ID: 0.53 mm) pulled using a micropipette puller (Narishige model PC-100) were used.

Viruses were delivered at a rate of 1 nL/s using a microsyringe pump and controller (RWD, model R-480). Following each injection, the micropipette was left in place for an additional 7 min to allow for viral diffusion. Following surgery, mice were maintained on a 12-h reverse light/dark cycle with food and water available *ad libitum* for approximately 2 weeks to allow for viral expression and surgical recovery before behavioral experiments began.

For optogenetic stimulation of PVT-NT terminals, a Cre-dependent virus, AAV2-EF1a-DIO-hChR2(H134R)-EYFP-WPRE-pA (titer 4.3 x 10^12, UNC Vector Core #AV4378Q), or a control virus, AAV2-hSyn-EYFP (titer 1.33E13 vg/ml; UNC Vector Core #TS221129), was injected into the PVT (300 nL; 15° angle; AP: -0.3 mm; ML: ±0.9 mm; DV: -3.7 mm). A fiber-optic cannula (1.25-mm-diameter ceramic ferrule, 300-µm core, 0.39 NA, 6-mm length; RWD) was implanted above the CeA (0° angle; AP: -0.95 mm; ML: ±2.7 mm; DV: -4.5 mm), BNST (0° angle; AP: 0.25 mm; ML: ±0.7 mm; DV: -4.1 mm), or NAc (0° angle; AP: 1.5 mm; ML: ±0.6 mm; DV: -4.8 mm). Fiber-optic cannula was secured into the skull using C&B Metabond L-Powder Cement Tooth Shade (Henry Schein #1869935) in combination with dental cement (mixed of Contemporary Ortho-Jet Powder and Liquid).

For optogenetic inhibition of PVT-NT neuronal cell bodies, a Cre-on/Flp-on virus pAAV5-nEF-Con/Fon-NPHR3.3-eYFP (a gift from the NAPE Center Molecular Genetics Resource Core at University of Washington) or the control virus AAV2-hSyn-EYFP was injected into the PVT (300 nL) using the same coordinates described above. The optical fiber was implanted above the PVT at a DV coordinate of -3.55 mm. To selectively target PVT-NT neurons projecting to the CeA, a retrograde Flp-recombinase virus rAAV-CMV-FLP-hGH-polyA (titer 5.21x1012 vg/ml, BrainVTA #R-26-K250117) was injected into the CeA (200 nL).

For fiber photometry recordings of PVT-NT terminals in the CeA, a Cre-dependent virus AAV8-Ef1a-DIO-GCaMP8s (titer 2.9x10^13 GC/ml) was injected into the PVT (300 nL), and a fiber-optic cannula was implanted above the CeA at a DV of -4.35 mm.

For dual-color calcium recordings in NTSR1-Cre mice, a 1:1:1 viral cocktail was injected into the CeA (250 nL) at the coordinates described above. The cocktail consisted of Cre-dependent AAV2/DJ-syn-DIO-jRGECO1a-WPRE (titer 3.13x10^12^, BrainVTA #DJ-10145-k241114), AAV1-EF1a-Coff/Fon-GCaMP6m (a gift from University of Washington), and either CRISPR-Cas9 guide viruses targeting NTSR1 rAAV-CMV-FLEX-NLS-hSaCas9-NLS-3XHA-bGH-polyA-U6-sasgRNA1 (titer 1-3 x10^12 GC/ml, a gift from University of Washington) and rAAV-CMV-FLEX-NLS-hSaCas9-NLS-3XHA-bGH-polyA-U6-sasgRNA2 (titer 1-3 x10^12 GC/ml, a gift from University of Washington), or a control guide virus AAV5-CMV-FLEX-SaCas9-U6-sgRosa26 (a gift from University of Washington). To target non-NTSR1-expressing CeA neurons projecting to the PAG, a retrograde Flp-recombinase virus rAAV-CMV-FLP-hGH-polyA (titer 5.21x10^12 vg/ml, BrainVTA #R-26-K250117) and a Flp-dependent virus tagged with a red fluorophore to confirm injection site AAV8-Ef1a-fDIO-mcherry (Titer 1.8x10^13 GC/ml; Addgene #114471) were injected into the PAG (200nL; 0° angle; AP: -4.24 mm; ML: ±0.4 mm; DV: -2.9 mm). A fiber-optic cannula was implanted above the CeA at a DV coordinate of -4.35 mm.

To confirm NT release from PVT terminals in the CeA, a ChrimsonR-expressing virus AAV5-Syn-FLEX-ChrimsonR-tdT (Titer 2.5 x 10^13^, Addgene #v200110) was injected into the PVT (300 nL). Either the NT sensor virus AAV2/9-hSyn-NTS2.0-WPRE-hGH-polyA (titer 1.08E13 vg/mL, BrainVTA #9-9932-K240220) or its mutant control, AAV2/9-hSyn-NTS2.0-mut-WPRE-hGH-polyA (BrainVTA), was injected into the CeA (250 nL), together with implantation of a fiber-optic cannula as described above.

For *in vivo* imaging neuronal calcium activity, NTSR1-Cre mice were injected with a Cre-dependent virus AAV9-syn-FLEX-jGCaMP8f-WPRE (titer ≥ 1×10¹³ vg/mL, Addgene #162379) into the CeA (300 nL). A 0.6-mm-diameter, 7.3-mm-long gradient-index (GRIN) lens was subsequently implanted above the injection site to enable *in vivo* imaging of neuronal calcium activity using a head-mounted miniature microscope (miniscope). The lens was secured to the skull using a combination of Metabond and dental cement.

For measuring extracellular neuronal activity of NT neurons in PVT in freely moving mice during discrimination task, a Cre-dependent ChR2 virus was injected into PVT Following viral injection, a Neuropixels 1.0 probe was assembled into a 3D printed custom holder, positioned above the PVT using a stereotaxic micromanipulator and slowly lowered into the brain to the final depth (DV: -4.50 mm). The probe holder was permanently secured to the skull using a combination of Metabond and dental cement. Mice were allowed to recover following surgery before subsequent electrophysiological recordings. For extracellular recordings in the CeA during discrimination task, either a CRISPR-Cas9 guide to knock-out NTSR1 or control guide (as described above) were injected together with AAV-Cre-GFP virus into CeA. A Neuropixels 1.0 probe was positioned through the CeA (DV: -5.05 mm) as described before.

To examine the expression of NTSR1 neurons in the CeA and its projection targets, a AAV1-hSyn-FLEX-mGFP-2A-Synaptophysin-mRuby (titer 2x10^13^, Addgene #71760) virus was injected into the CeA (120nL; coordinates ( 0° angle, AP: -0.95 mm, ML: +/-2.71 mm, DV: -4.85 mm). Mice were intracardially perfused (see below) 3 weeks after surgery to allow recovery and virus expression.

### In vivo pharmacology

Bilateral guide cannulae (O.D. 0.48 mm, 26 G, 6-mm pedestal, M3.5; RWD) were implanted above the CeA in wild-type C57BL/6J mice (angle: 10°; AP: -0.95 mm; ML: ±3.6 mm; DV: -4.2 mm).

Cannulae were secured to the skull using Metabond and dental cement. Dummy cannulae were inserted into the guide cannulae to prevent blockage. Mice were allowed to recover for 1 week before behavioral experiments.

The NTSR1 antagonist SR 48692 (Tocris, cat. no. 3721; 200 nM), dissolved in DMSO, or neurotensin (Sigma-Aldrich, CAS No. 39379-15-2; 500 ng/µL), dissolved in 5% acetic acid, was bilaterally infused through the guide cannulae at a volume of 0.4 µL per hemisphere over 4 min, at a flow rate of 0.05 µL/min. Following infusion, injectors were left in place for an additional 5 min to allow for drug diffusion and minimize backflow. Injectors were then removed, and mice were allowed an additional 5 min before starting the motivational conflict task.

Following completion of the experiments, cannula placements were verified by infusing cholera toxin subunit B (CTB) conjugated to Alexa Fluor 555 (ThermoFisher #C34776) through the guide cannulae (2 mg/mL in 1X PBS). Only mice with correctly positioned cannulae in both hemispheres were included in the final analysis.

### Discrimination task

Mice were trained in three different training blocks before the discrimination task. First, mice were trained in a similar tone-sucrose association paradigm in which mice received 120 pairs of tone-sucrose association. 15 μl of 30% sucrose was delivered into the port 2 s after the onset of a 2 kHz, 60 dB pure tone. The tone lasted for 10 s unless mice made a port entry after the conditioned stimulus (CS) onset. The session consisted of 120 sucrose trials. This protocol was repeated for four days. On the fifth day, mice received an additional 9 kHz, 60 dB tone which was followed by nothing (neutral trial). The tone lasted for 20 s. The session still consisted of 120 trials and sucrose and neutral trials were randomly selected at 50% probability. This protocol was repeated for two days. Following this, mice received one day of tone-shock conditioning and one day of tone-shock recall task. During the tone-shock conditioning, mice experienced a distinct tone (20 kHz, 60 dB), which lasted for 10 s, followed by 0.2s 0.5mA footshock. Then, mice experienced the three-cued discrimination task, in which sucrose, neutral, and shock trials was randomly selected at 50%, 25%, and 25% probability, respectively. For CeA recordings, neutral cue training was omitted and mice were recorded during a discrimination task containing only sucrose and shock tones at 75% and 25% probability.

### Motivational conflict task

Following overnight food restriction, mice were trained and tested in sound-attenuating operant conditioning chambers (Med Associates). During the initial training phase, mice were trained under a fixed-ratio 1 (FR1) schedule, in which a single nose poke into the designated active aperture resulted in the delivery of a sucrose reward (30%, 10 µL). Upon each nose poke, a cue light located inside the active aperture was illuminated, and a white noise stimulus was presented. Sucrose was delivered through a reward port located on the opposite side of the chamber (**Fig 1a**). Mice were considered to have acquired the FR1 task once they obtained at least 40 sucrose rewards per session for three consecutive days. Mice were then transitioned to a fixed-ratio 3 (FR3) schedule, requiring three nose pokes into the active aperture to obtain a sucrose reward. The same performance criterion was used to determine successful acquisition of the FR3 schedule.

Following FR3 training, mice were tested in the motivational conflict task (Conflict). During this task, mice continued to obtain sucrose rewards under the FR3 schedule; however, a foot shock (0.5 s) was delivered upon entry into the sucrose port. Shock intensity progressively increased every five trials, starting at 0.02 mA and following this formula: (0.02)^(1.5)1,2,3,etc^. For miniscope experiments, mice were exposed to different trials randomly presented after nose pokes where they receive a reward-only (R), a shock-only with no reward (S), or a reward paired with shock (RS).

### Video scoring

Flinching responses to foot shock and risk-assessment behaviors were manually scored from video recordings using Behavioral Observation Research Interactive Software (BORIS, version 10.0.2) by an experimenter blinded to experimental conditions.

#### GLM-HMM

Each sucrose delivery in the conflict session was treated as one trial, and each trial was classified as fast or slow collection. Collection was slow when port-entry latency exceeded 1.66 times the mouse’s median latency in no-shock FR3 sessions; where no baseline was available, a 4 s cutoff was used instead. Sessions with 10-50 rewards were included, and trials above 0.5 mA were excluded. We fit a Bernoulli GLM-HMM (Ashwood et al., 2022)^56^ by expectation-maximization, with weights and transition probabilities shared across all sessions. Each state had its own logistic weights on six trial-wise inputs, all except the bias z-scored within session: a bias term, trial position in the session, active and inactive nose pokes since the previous reward, port checks during the intertrial interval, and log FR3 completion time. The number of states was selected by ten-fold cross-validation with folds split by mouse, comparing held-out log-likelihood for K = 1 (a standard GLM), 2 and 3. Each trial was assigned to its most probable state by forward-backward decoding. States were named by their fitted bias: S0, with a negative bias, as the avoidance state, and S1 and S2 as approach states.

### Pose estimation and keypoint-MoSeq

Body keypoints (nose, spine, tail base and limbs) were tracked with DeepLabCut (Mathis et al., 2018)^55^ in videos recorded at 30 frames per second. From these we computed nose distance to each port, speed and turning rate; a mouse was considered at a port when its nose was within 40 px of it. Keypoint trajectories were segmented into 72 syllables with keypoint-MoSeq (Weinreb et al., 2024)^57^. Syllables were grouped into eight motifs by hierarchical clustering of syllable similarity, cut at a distance of 0.7 px. Each motif was named from its DeepLabCut profile across bouts of at least 3 frames: time spent at each port, approach or departure from each port (a change in nose-port distance of more than 15 px over the bout), speed and turning. For each trial, we measured the fraction of FR3 work-period frames spent in each motif, averaged these within session for each GLM-HMM state, and expressed state differences as S0 -S1 in percentage points.

### Statistics

Cross-validated log-likelihoods and per-state action profiles were compared with one-way repeated-measures ANOVA, using Greenhouse-Geisser correction where sphericity was violated. Comparisons at matched shock intensity used a two-way mixed-effects model (state × shock range, with mouse as a random effect). Post hoc paired two-tailed t-tests were Holm-Šidák corrected.

### Optogenetics

PVT-NT terminals in the CeA, BNST, and NAc were optogenetically stimulated using 5-ms pulses delivered at 40 Hz (473 nm wavelength, 10 mW). Stimulation was administered at two distinct behavioral time points: during nose pokes and during reward-port entry, in separate Conflict sessions. In a separate set of experiments, PVT-NT neuronal cell bodies were optogenetically inhibited (593 nm wavelength,10 mW) at the same behavioral time points used for terminal stimulation.

### Fiber photometry calcium recordings

Fiber photometry signals were continuously recorded throughout the entire Conflict task session using 410-nm excitation as an isosbestic reference for motion correction and 470- and/or 560-nm excitation to measure calcium-dependent fluorescence. Signals were acquired using an RWD R811 fiber photometry system at a sampling frequency of 15 Hz or 10 Hz per wavelength and stored for offline analysis. Following completion of behavioral experiments, photometry data were processed using custom MATLAB scripts (MathWorks).

Corrected fluorescence signals were normalized to z-scores using the mean and standard deviation calculated across the baseline period. Behavioral event timestamps were subsequently used to extract and align z-scored fluorescence signals to specific behavioral events of interest.

Event-aligned fluorescence traces were used to assess changes in neuronal activity associated with individual behaviors.

#### Optogenetics and NT sensor recordings

NT sensor fluorescence was continuously recorded using a fiber photometry system (RWD R811), with 410-nm excitation as an isosbestic reference for motion correction and 470-nm excitation to measure sensor-dependent fluorescence. A 300 sec baseline recording was acquired before optogenetic stimulation. Stimulation was delivered through the implanted optical fiber using 5-ms light pulses at 40 Hz for 0.7 sec per stimulation train, which consistent with the duration of optogenetic manipulation at footshock in **Figure 3**. Stimulation trains were repeated throughout an approximately 20-min recording session while NT sensor fluorescence was recorded simultaneously. Photometry signals and stimulation timestamps were stored for subsequent offline analysis. Corrected fluorescence NT sensor signals were processed with 470/410 (Wang et al., 2026).

### In vivo calcium recordings

Data were collected using Inscopix system. Miniscope recordings were triggered via TTL signal for the duration of each behavioral session, with the miniscope connected to an active commutator.

Data was down sampled 4x and recorded at 10 Hz. Raw videos were processed in Inscopix data processing software to spatial filter and motion correct.

### Imaging and preprocessing

Single-photon calcium movies were motion-corrected and segmented with CNMF-E (Inscopix Data Processing Software); only cells retained after manual curation were analyzed, giving 192 neurons from 7 mice (control 141 neurons, 4 mice; *Ntsr1* cKO 51 neurons, 3 mice). Traces were resampled to 10 Hz and converted to session-wide z-scores. Miniscope and MED-PC clocks were aligned on the GPIO sync pulse. No temporal smoothing was applied.

### Event alignment and normalization

Traces were interpolated onto a 0.1-s grid relative to each event and z-scored per neuron and per trial to that trial’s own 2-s pre-event baseline, so all panels are in standard deviations of pre-event activity. Events were FR3 completion (nosepoke), first port entry (R and RS) and shock onset (S) in **c**-**e**; in **f** both S and RS trials were aligned to shock onset.

### Clustering

For each neuron the four event-averaged traces (-2 to +2 s) were concatenated and divided by the neuron’s maximum absolute value. Control and cKO neurons were pooled and clustered together: principal components explaining 80% of the variance (13 PCs) were submitted to k-means with 100 initializations, and k = 5 was chosen as the elbow of the inertia curve over k = 1-20. Clusters were named by their mean 0-2 s response to each event. Session thirds were defined per mouse as consecutive thirds of its complete 5-trial blocks; because each block contains one R, one S and three RS trials, every third holds matched numbers of all trial types while shock intensity escalates across them. Responses were compared across thirds by repeated-measures one-way ANOVA with neuron as subject, Holm-corrected across the 20 cluster × event tests.

### Shock-intensity coding

Intensity level was defined as log1.5(mA / 0.02). Within each mouse, each neuron’s weight was the ordinary least-squares slope of its mean 0-2 s shock-only response on intensity level across that mouse’s S trials, and the weight vector was scaled to unit L2 norm so that projections do not scale with neuron number or weight magnitude (targeted dimensionality reduction; Mante et al., 2013). Projected activity on a trial is the weighted sum of neuronal activity.

RS trials were projected onto weights from all S trials, since RS trials never contribute to the weights; S trials, where used, were projected onto weights recomputed from all other S trials of that mouse. Low, intermediate and high denote the session thirds defined above. Genotype and intensity were tested by two-way ANOVA with trials as the unit and Sidak-corrected genotype comparisons per third; the same comparison was repeated with mice as the unit (mixed ANOVA, genotype between, third within), because trials from one mouse are not independent.

### Weighted-sum fit

For each neuron, the trial-averaged RS trace was fitted by ordinary least squares as RS(t) = a*S(t) + b*R(t) + c over 0 to 4 s, where S(t) and R(t) are that neuron’s own trial-averaged traces (a weighted linear sum, as used for multisensory integration; Morgan et al., 2008). The coefficients a and b are the shock and reward weights and fit quality is reported as R2. Genotype effects on a and b were tested by linear mixed model with mouse as a random intercept. Results were similar for a 0-2 s fitting window.

### In vivo electrophysiology and phototagging

Recordings were made in freely moving mice at 30 kHz. Spikes were sorted with Kilosort and manually curated in Phy. At the end of each session, aPVT^NT^ neurons were identified by blue-light photostimulation (1 Hz); units were classified as phototagged according to short-latency, light-evoked excitation and waveform similarity to spontaneous spikes. Probe tracks were verified histologically.

### Single-unit analysis

Spikes were binned at 100 ms around cue onset, averaged across trials for each neuron, cue and block, and z-scored to the 1-s pre-cue baseline. High-reward and high-shock blocks were averaged. The cue response was the mean z-score 0-1 s after cue onset. PSTHs were smoothed for display only (Gaussian kernel, σ = 70 ms). Basal firing rate was the mean intertrial firing rate, excluding -1 to +10 s around each cue onset (PVT, n = 330; PVT^NT^, n = 46 neurons).

### Hierarchical clustering

Trial-averaged z-scored responses to the three cues (-2 to +5 s) were concatenated per neuron and smoothed. Neurons from deprived, satiated and stressed sessions were pooled, giving 371 neurons (321 PVT, 50 PVT^NT^). Neurons were clustered by agglomerative hierarchical clustering (complete linkage, correlation distance), yielding six clusters. Cluster proportions were compared between populations with a χ² test and per cluster with two-sided Fisher’s exact tests, Bonferroni-corrected across six clusters.

### Population decoding

For each state, single-trial activity was z-scored to a 5-s pre-cue baseline and averaged 0-5 s after cue onset, and neurons from all sessions in that state were combined into a pseudo-population. On each of 100 resamples, 30 trials per cue were drawn at random, and a linear support vector machine was trained to classify cue identity with five-fold cross-validation.

Within each fold, features were standardized and reduced to five principal components using training data only. Chance (33.3%) was confirmed by repeating the procedure with shuffled cue labels (250 shuffles). To assess the contribution of aPVT^NT^ neurons, decoding with all neurons was compared with decoding after removing all aPVT^NT^ neurons, and the resulting drop in accuracy was compared with a null distribution from removing the same number of randomly selected non-specific PVT neurons (100 subsets).

### Real time place preference test (RTPP)

All mice undergoing optogenetic stimulation or inhibition experiments were tested in a real-time place preference (RTPP) paradigm using a three-compartment arena (dimensions: 57 cm length, 23.5 cm width, 17.3 cm height) consisting of a white zone, a central zone, and a checkerboard zone. The white zone was distinguished by white walls and a smooth floor, whereas the checkerboard zone had checkerboard-patterned walls and a rough floor. The central zone contained transparent walls and a smooth floor.

Each session began with a 5-min habituation period during which mice were allowed to freely explore the entire arena without optogenetic manipulation. This was followed by a 10-min test period during which optogenetic stimulation (40 Hz, 473 nm, 10 mW) or inhibition (593.5 nm,10 mW) was delivered in one of the two conditioning zones (white or checkerboard), with the assigned zone counterbalanced across animals. RTPP testing was conducted over two consecutive days. On day 1, stimulation or inhibition was paired with one zone, whereas on day 2, the same manipulation was paired with the opposite zone.

### Data analysis

Total distance traveled and time spent in the stimulation/inhibition-associated and non-stimulation/inhibition-associated zones were quantified using EthoVision XT software (Noldus Information Technology, Wageningen, The Netherlands). Preference scores were calculated separately for the habituation and test periods by dividing the time spent in the stimulation/inhibition-associated zone by the total time spent in both conditioning zones. Difference scores were calculated by subtracting the habituation preference score from the test-period preference score:

Initial Preference score: [(Time in stimulation or inhibition zone) - (Time in non-stimulation or non-inhibition zone)]/ [(Time in stimulation or inhibition zone) + (Time in non-stimulation or non-inhibition zone)]

Preference score: (Initial score during stimulation or inhibition) - (Initial score during habituation)

### Fear conditioning

Tone-shock pairings were delivered with randomized inter-trial intervals (mean 70.4 s, range 59.2-89.2 s), giving a session length of ∼18 min. Fiber photometry events were recorded relative to tone onset and shock onset using the fiber photometry system and 410-nm for motion correction and 470 nm excitation as described before.

### Behavioral tracking and scoring

Sessions were video-recorded at 30 frames/s (800 × 600 pixels; WhiteMatter LLC). Body parts were tracked with DeepLabCut, and the filtered output was used for all analyses. Per frame, body position was taken as the median of the nose, head, shoulder and trunk markers, restricted to markers with likelihood > 0.9 that fell within 60 px of the joint median of the retained markers, so that a single mislabeled part did not displace the estimate. Displacements exceeding 40 px between consecutive frames were treated as tracking failures, discarded and linearly interpolated, and the resulting trace was median-filtered over 5 frames. Speed was computed from frame-to-frame displacement and smoothed over 0.2 s. Pixel-to-centimeter conversion was measured from the chamber floor rather than assumed: the 24 grid rods of the ENV-307W floor (0.889 cm pitch; 21.59 × 18.08 cm working area) were detected in the recorded frames, yielding 22.5 px/cm (22.41-22.57 px/cm across chambers), in agreement with the ratio of the tracked positional extent to the floor dimensions.

Freezing was defined as speed below 0.59 cm/s sustained for at least 1 s. Freezing behavior during tone presentations was further validated by manually scored duration using BORIS behavioral observation software. Darting was defined as speed, smoothed over 0.5 s, reaching at least 15.7 cm/s for at least 0.2 s. Peak acceleration of a darting bout was taken as the maximum of the time derivative of the smoothed speed within the bout. Bouts were assigned to epochs by their onset: cue freezing comprised bouts beginning and ending between tone onset and shock onset; shock-induced darting, bouts with onsets from 0.5 s before to 2 s after shock onset; ITI darting, bouts with onsets outside the interval from tone onset to shock onset + 10 s. For photometry analyses, only bouts separated by at least 2 s from the nearest bout of the same type, and with at least 2 s of recording on either side, were retained, so that the pre-onset baseline was free of the same behavior.

### Video-photometry alignment

Video and photometry were acquired on independent clocks and aligned post hoc by a single constant offset per session. Candidate offsets from -150 to +150 s were searched in 1/30 s steps, and the offset maximizing mean tracked speed in the 0-1.5 s following the nine shock TTLs was selected. The residual latency from shock TTL to movement onset was 0-0.37 s across sessions, consistent with a true reaction time rather than a timing error.

### Photometry processing

Signals were acquired at 10 Hz. For each channel, the raw trace was divided by the baseline fit returned by the acquisition software, and the motion-corrected signal computed as ΔF/F = (F470/F470,fit)/(F410/F410,fit) - 1. For each behavioral bout, ΔF/F was z-scored to the mean and standard deviation of the 2 s immediately preceding bout onset; the response was the mean z-score from bout onset to bout offset, and peri-event traces are shown from 2 s before to 2 s after onset. Bout-level values were averaged within mouse before group comparison, so that n refers to mice.

### General histology

### Preparation of fixed sections

Following optogenetic, photometry, and pharmacological experiments, mice were deeply anesthetized with isoflurane and transcardially perfused with ice-cold saline followed by ice-cold 4% paraformaldehyde (PFA) in phosphate-buffered saline (PBS; pH 7.3). Brains were extracted, post-fixed overnight in 4% PFA, and subsequently transferred to 30% sucrose in PBS for cryoprotection. Coronal sections (40 µm thick) were collected using a sliding microtome (Microm HM450, Thermo Scientific) and stored in PBS at 4°C until further processing for histological analysis.

### Immunofluorescence

To enhance the visualization of EYFP- and jRGECO-tagged viral expression, free-floating brain sections were first incubated in a blocking solution containing either donkey serum (Sigma Aldrich # MFCD00243224) or goat serum (Millipore Sigma # S26) diluted in PBS with Triton X-100 (PBS-T) for 1 hour at room temperature (RT) to minimize nonspecific antibody binding. Sections were then washed once in PBS (10 min) and incubated overnight at RT with either rabbit anti-GFP primary antibody (1:1,000; Thermo Fisher # A11122) or mouse anti-RFP primary antibody (1:1000; Invitrogen #MA5-15257). Following three washes in PBS, sections were incubated for 2 hours at RT with a donkey anti-rabbit secondary antibody conjugated to Alexa Fluor 488 (1:1,000; Thermo Fisher # A21206) or goat anti-mouse secondary antibody conjugated to Alexa Fluor 555 (1:1000; Invitrogen # A32727. Sections were subsequently washed three times in PBS, mounted onto microscope slides using DAPI-containing mounting medium (Fisher Scientific # 50-347-16), and coverslipped.

### Fluorescence microscopy

Fluorescence images were acquired using a Keyence BZ-X1000 series microscope (Keyence, Japan). Images were initially acquired at 2X magnification to capture the entire tissue section and generate stitched images for anatomical reference.

Higher-magnification images (4X or 10X) were subsequently acquired to confirm viral expression and verify the locations of implanted optical fibers or cannulas.

### Statistics

All analyses were performed in GraphPad Prism, MATLAB, and Python. Two-group comparisons used paired or unpaired one- or two-tailed t-tests; three or more groups used one-, two- or three-way ANOVA with repeated measures as appropriate. Parametric or nonparametric tests were selected based on normality and homogeneity of variance assumptions. Significance threshold was P ≤ 0.05

## Author Contributions

V.O.P. and H.L. conceived and designed the experiments. V.O.P. performed stereotaxic surgeries, conducted all behavioral experiments, and contributed to data analysis and figure preparation.

A.D.M. and J.L. performed behavioral scoring and, together with S.J. and C.P., assisted with behavioral experiments. A.D.M. and K.Z. performed histological verification with assistance from S.J. S.V. and W.G. performed stereotaxic surgeries, and S.V. also conducted behavioral experiments. S.D. performed histological experiments and analyzed the corresponding data. Y.S. provided guidance on Neuropixels holder design. Y.L. provided guidance on NTS sensors. R.R.P. provided substantial intellectual input and contributed to scientific discussions. H.L. supervised the study, contributed to figure preparation, and data analysis. V.O.P and H.L wrote the manuscript. All authors contributed to editing the manuscript.

## Acknowledgments

We thank Drs. Kay Tye and Gina Leinninger for generously providing the NTS-Cre and NTSR1-Cre mice. We thank the NAPE Center Molecular Genetics Resource Core at University of Washington (supported by P30 DA048736) and Dr. Selena Schattauer for providing CRISPR-related viruses and other viruses listed in the Method.

H.L. was supported by the National Institute of Drug Abuse (R00DA055111), the National Institute on Alcohol Abuse Alcoholism (R01AA031656), the BBRF Young Investigator Grant (32040), and the Whitehall Foundation (2024-12-037).

R.R.P. was supported by the National Institute on Alcohol Abuse and Alcoholism (R00AA029180), the National Institute of Mental Health (R01MH139476), and the Whitehall Foundation (2026-05-132).

Y.S. was supported by the National Eye Institute (R00EY033850) and the Esther A. & Joseph Klingenstein Fund.

Y.L was supported by the National Natural Science Foundation of China (32525003), the National Key R&D Program of China (2023YFE0207100), and the New Cornerstone Science Foundation through the New Cornerstone Investigator Program.

## Competing Interests

The authors declare no competing interests.

## Data Availability

Raw values associated with each figure panel can be found in the source data files upon publication.

## Code Availability

Custom code used for data analysis is available from the corresponding author upon reasonable request and will be made publicly available upon publication.

---

**EXTENDED DATA FIGURE 1.**
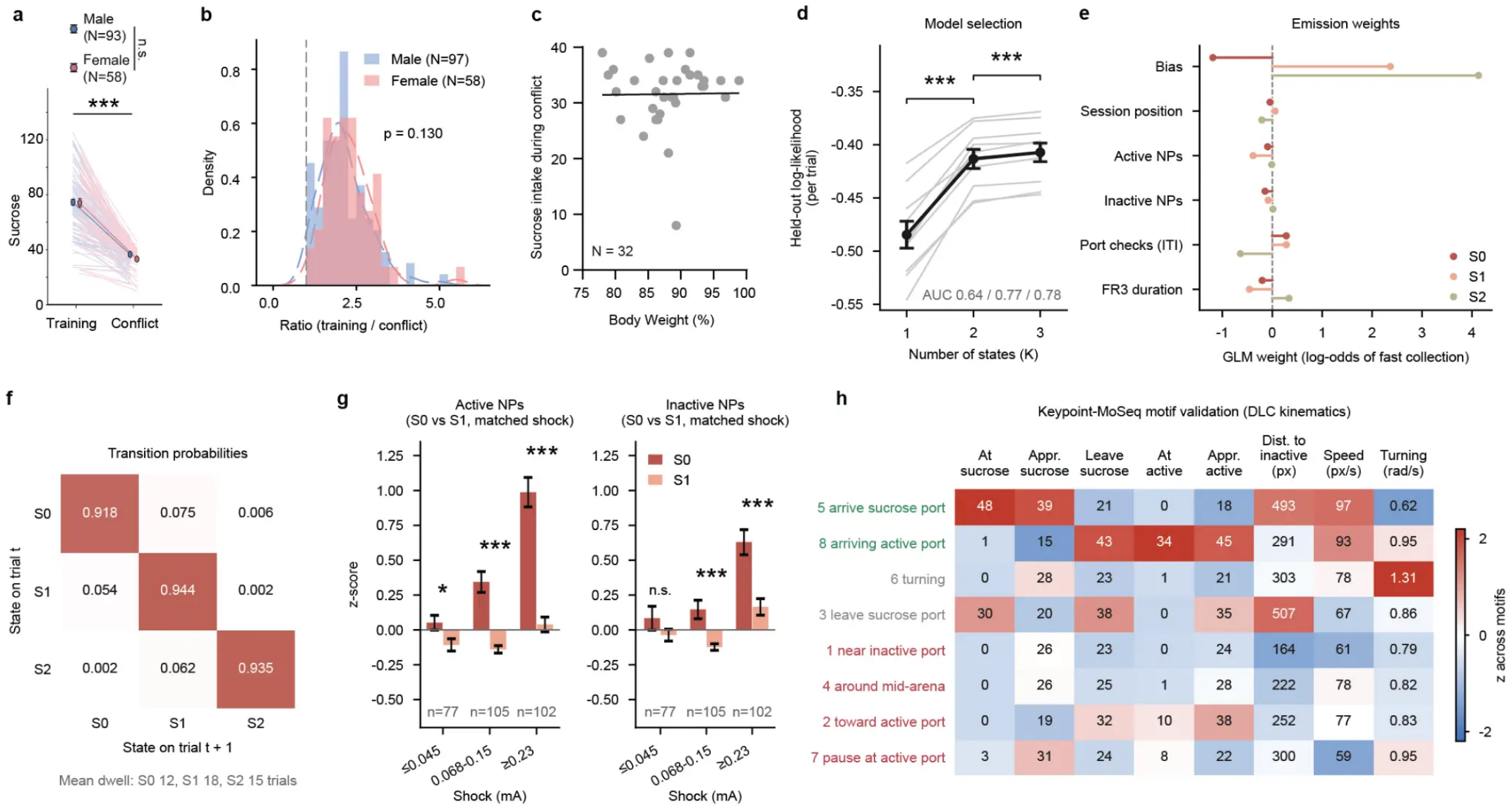
Conflict suppression does not depend on sex or food restriction, and a three-state GLM-HMM validation. **a,** Punishment significantly suppresses sucrose intake in both male (n = 93) and female (n = 58) mice, with no significant sex difference in suppression. *Two-way mixed ANOVA (session x sex); main: F_(1,149)_ = 561.8, ***p < 0.001; sex: F_(1,149)_ = 0.11, p = 0.739.* **b,** Conflict-induced suppression of reward seeking does not differ between sexes. Distribution of the suppression ratio (mean sucrose intake in the last FR3 training sessions / sucrose intake in the conflict session) for males (n = 97) and females (n = 58), with kernel density estimates (dashed curves). The vertical dashed line marks no suppression (ratio = 1). *Two-sided Mann-Whitney U test, p = 0.13.* **c,** Sucrose intake under conflict does not depend on the degree of food restriction. Sucrose intake in the conflict session plotted against original body weight. **d,** Three hidden states predict held-out behavior better than one or two. Held-out log-likelihood per trial for models with K of 1, 2 and 3 states. Ten-fold cross-validation with folds split by mouse. *One-way repeated-measures ANOVA with Holm-Šidák correction. F_(2,18)_ = 138.6, ***p < 0.001.* **e,** Emission weights of the three-state model. Each state links task features to reward collection differently. **f,** Behavioral states persist across trials. Fitted transition probabilities from the state on trial t to the state on trial t + 1. **g,** S0 and S1 diverge in nose-poking under identical shock. Values are within-session means (z-scored; mean ± s.e.m.) for sessions containing both states in that range (n is session). *Two-way mixed-effects model with Holm-Šidák correction. *p < 0.05, ***p < 0.001.* **h,** Keypoint-MoSeq motifs correspond to distinct locations and movements in the arena. DeepLabCut-derived measures for each motif, frame-weighted across all syllable bouts of ≥ 3 frames.

**EXTENDED DATA FIGURE 2.**
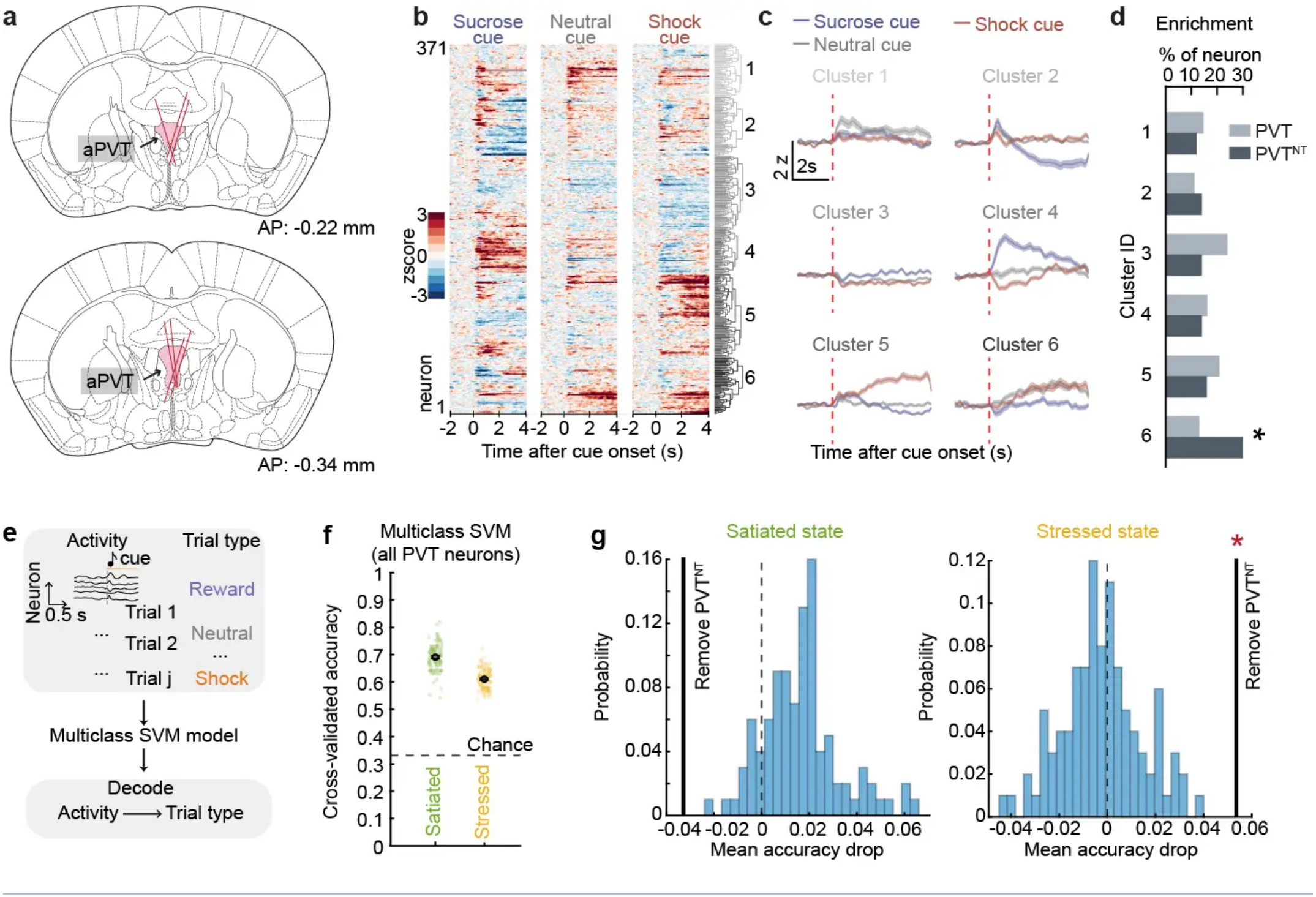
Functional heterogeneity and state-dependent contributions of PVT^NT^ neurons to cue encoding. **a,** Histological verification of Neuropixels probe tracks targeting the anterior paraventricular thalamus (aPVT). **b,c,** Unsupervised hierarchical clustering of cue-evoked activity from all recorded aPVT neurons reveals six distinct functional response profiles. Heatmaps show z-scored neuronal activity aligned to sucrose-, neutral- and shock-predictive cue onset (**b**), with corresponding average responses for each cluster (**c**). **d,** Phototagged aPVT^NT^ neurons are preferentially enriched in cluster 6 compared with non-specific PVT neurons. Cluster 6 is characterized by responses to shock- and neutral-predictive cues but minimal responses to sucrose-predictive cues. *Two-sided Fisher’s exact test, **p = 0.005; Bonferroni-corrected across six clusters, *p = 0.03.* **e,** Schematic of a three-class support vector machine (SVM) classifier trained to decode sucrose-, neutral- and shock-predictive cue identity from aPVT population activity. **f,** aPVT population activity supports above-chance decoding of cue identity in both free-fed (n = 138 neurons) and repeated shock exposure conditions (n = 102 neurons; chance, 33.3%; label-permutation test, 250 shuffles, p = 0.004 for each condition). Dots show 100 resampled, trial-matched pseudo-populations (30 trials per cue; five-fold cross-validation). **g,** Removing aPVT^NT^ neurons significantly reduce decoding accuracy compared with random neuronal removal following repeated shock exposure (one-tailed empirical p = 0.0099), but not under free-fed conditions (p = 1.00).

**EXTENDED DATA FIGURE 3.**
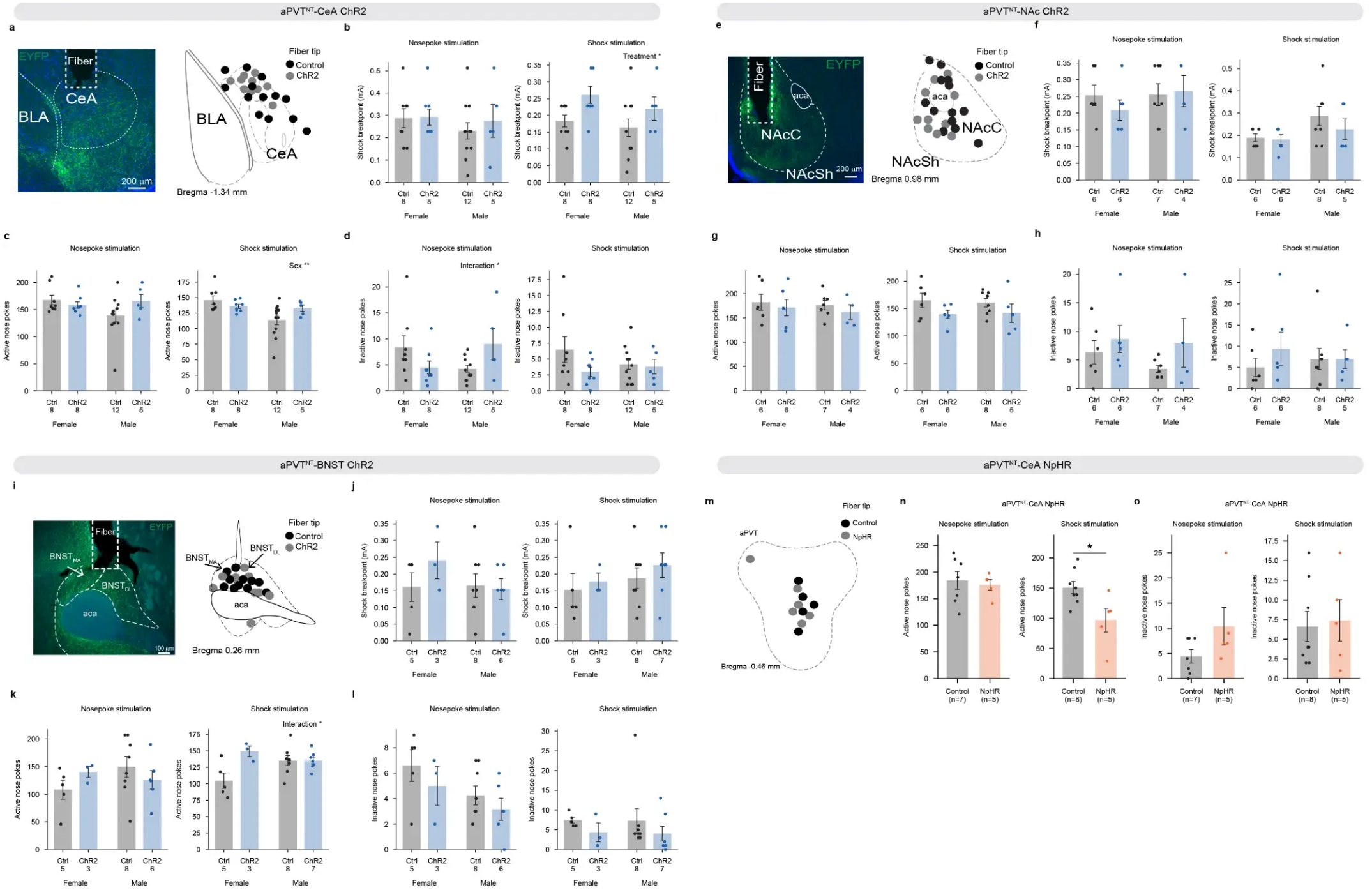
Effects of projection-specific optogenetic manipulation of aPVT^NT^ neurons on punishment breakpoint and nosepokes. **a,** Optical fiber placement for aPVT^NT^-CeA ChR2 stimulation. **b,** Stimulation during shock, but not during nose-poking, raises the shock breakpoint. The shock breakpoint is the highest shock intensity reached in the session; an intensity counts as reached only if at least 3 rewards were earned at that level. EYFP females (n = 8), EYFP males (n = 12), ChR2 females (n = 8) and ChR2 males (n = 5). *Two-way ANOVA (treatment x sex); nosepoke stimulation: treatment F_(1,29)_ = 0.26, p = 0.613; sex F_(1,29)_ = 0.82, p = 0.372; interaction F_(1,29)_ = 0.19, p = 0.668; shock stimulation: treatment F_(1,29)_ = 6.11, *p = 0.02; sex F_(1,29)_ = 1.11, p = 0.300; interaction F_(1,29)_ = 0.14, p = 0.713.* **c,** Stimulation does not change active nose-poking. *Two-way ANOVA (treatment x sex); nosepoke stimulation: treatment F_(1,29)_ = 0.52, p = 0.476; shock stimulation: treatment F_(1,29)_ = 0.25, p = 0.622; sex F_(1,29)_ = 8.34, **p = 0.007.* **d,** Stimulation does not change inactive nose-poking. *Two-way ANOVA (treatment x sex); nosepoke stimulation: treatment F_(1,29)_ = 0.01, p = 0.919; interaction F_(1,29)_ = 6.83, *p = 0.014; shock stimulation: treatment F_(1,29)_ = 2.46, p = 0.128.* **e,** Optical fiber placement for aPVT^NT^-NAc ChR2 stimulation. **f,** NAc stimulation does not change the shock breakpoint. *Nosepoke stimulation: EYFP females (n = 6), EYFP males (n = 7), ChR2 females (n = 6) and ChR2 males (n = 4); shock stimulation: EYFP females (n = 6), EYFP males (n = 8), ChR2 females (n = 6) and ChR2 males (n = 5). Two-way ANOVA (treatment x sex); nosepoke stimulation: treatment F_(1,19)_ = 0.30, p = 0.591; shock stimulation: treatment F_(1,21)_ = 0.88, p = 0.359. No sex or interaction effects (all p > 0.05).* **g,** NAc stimulation does not change active nose-poking. *Two-way ANOVA (treatment x sex); nosepoke stimulation: treatment F_(1,19)_ = 0.71, p = 0.409; shock stimulation: treatment F_(1,21)_ = 3.98, p = 0.059.* **h,** NAc stimulation does not change inactive nose-poking. *Two-way ANOVA (treatment x sex); nosepoke stimulation: treatment F_(1,19)_ = 2.24, p = 0.151; shock stimulation: treatment F_(1,21)_ = 0.55, p = 0.467.* **i,** Optical fiber placement for aPVT^NT^-BNST ChR2 stimulation. **j,** BNST stimulation does not change the shock breakpoint. *Nosepoke stimulation: EYFP females (n = 5), EYFP males (n = 8), ChR2 females (n = 3) and ChR2 males (n = 6); shock stimulation: EYFP females (n = 5), EYFP males (n = 8), ChR2 females (n = 3) and ChR2 males (n = 7). Two-way ANOVA (treatment x sex); nosepoke stimulation: treatment F_(1,18)_ = 0.29, p = 0.597; shock stimulation: treatment F_(1,19)_ = 0.78, p = 0.389. No sex or interaction effects (all p > 0.05).* **k,** BNST stimulation does not change active nose-poking. *Two-way ANOVA (treatment x sex); nosepoke stimulation: treatment F_(1,18)_ = 0.04, p = 0.844; shock stimulation: treatment F_(1,19)_ = 3.24, p = 0.088; interaction F_(1,19)_ = 6.43, *p = 0.02.* **l,** BNST stimulation does not change inactive nose-poking. *Two-way ANOVA (treatment x sex); nosepoke stimulation: treatment F_(1,18)_ = 1.54, p = 0.231; shock stimulation: treatment F_(1,19)_ = 1.46, p = 0.242.* **i,** Optical fiber placement for aPVT^NT^-CeA NpHR inhibition. **j,** Inhibition of PVT^NT^-CeA neurons during shock, but not during nose-poking, lowers active nose-poking. *Nosepoke inhibition: EYFP (n = 7) and NpHR (n = 5); shock inhibition: EYFP (n = 8) and NpHR (n = 5). Two-sided Welch’s t-test; nosepoke inhibition: t_(9.3)_ = 0.43, p = 0.68; shock inhibition: t_(6.2)_ = 2.45, *p = 0.048.* **k,** Inhibition of PVT^NT^-CeA neurons does not change inactive nose-poking. *Two-sided Welch’s t-test; nose-poke inhibition: t_(5.0)_ = 1.50, p = 0.192; shock inhibition: t_(8.0)_ = 0.24, p = 0.819*.

**EXTENDED DATA FIGURE 4.**
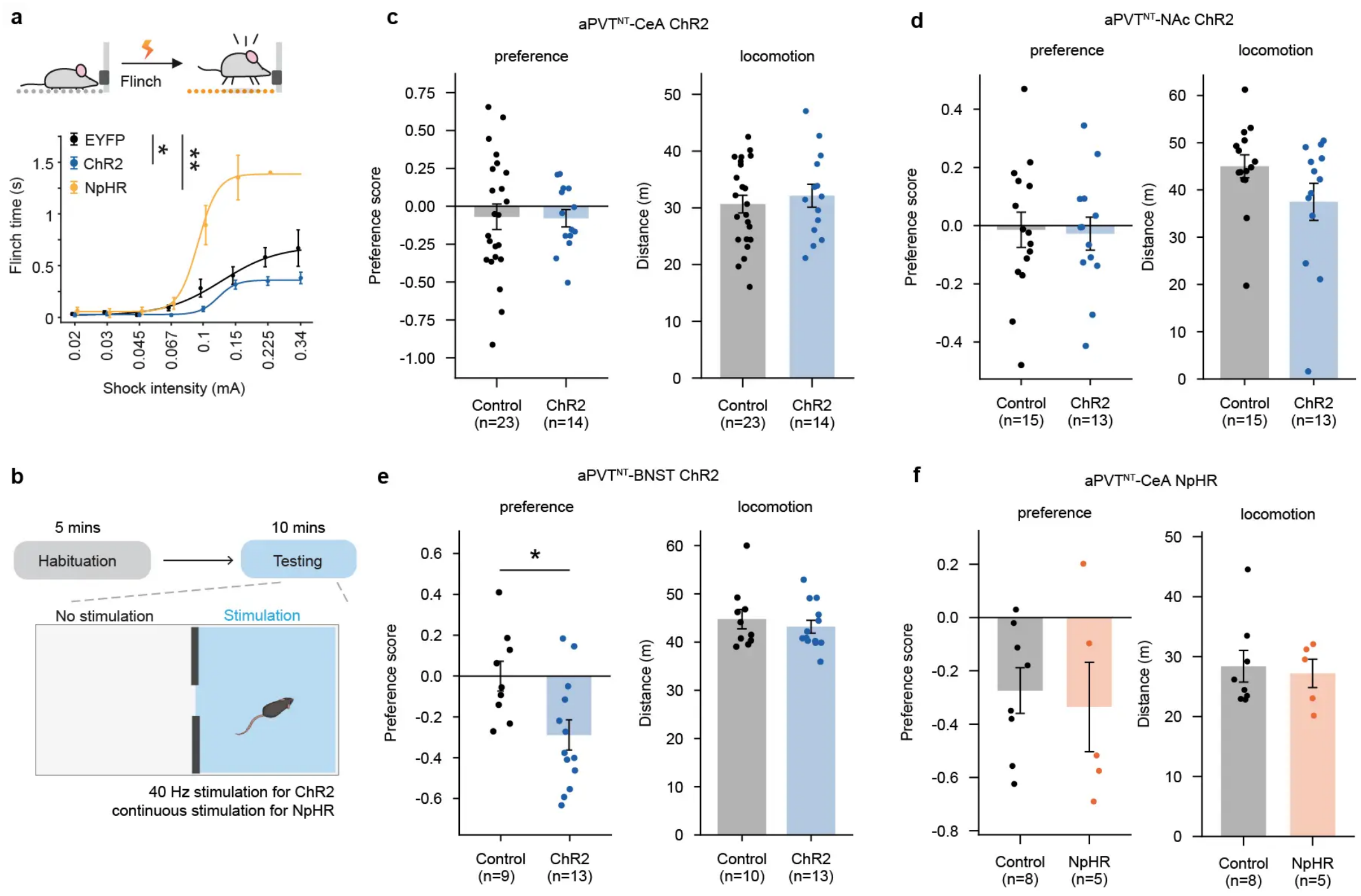
Effects of aPVT^NT^ projection manipulation on shock-induced flinch behavior and real-time place preference. **a,** Bidirectional manipulation of aPVT^NT^-CeA projection alters acute shock reactivity, with optogenetic activation reducing and inhibition increasing footshock-evoked flinch duration across increasing shock intensities. *EYFP n = 25, ChR2 n = 12, NpHR n = 5; curves are four-parameter logistic fits to group means. Two-way mixed-effects model (group x shock intensity, random intercept per mouse) with likelihood-ratio tests and Šídák-corrected post hoc comparisons. ChR2 vs EYFP (0.02-0.34 mA): group X^2^(1) = 5.50, *p = 0.019; group x intensity X^2^(7) = 14.67, p = 0.041; post hoc at 0.225 mA p = 0.018. NpHR vs EYFP (0.02-0.15 mA): group X^2^ (1) = 10.38, **p = 0.0013; group x intensity X^2^(5) = 45.57, p < 0.001; post hoc at 0.1 and 0.15 mA, both p < 0.001.* **b,** Schematics of real-time place preference. **c,** Optogenetic activation of aPVT^NT^-CeA projection does not significantly alter preference or locomotion in a real-time place preference assay. *Two-tailed Welch’s t-test. ChR2: EYFP n = 23, ChR2 n = 14; preference score: t_(34.6)_ = 0.09, p = 0.926; distance: t_(27.3)_ = 0.58, p = 0.569.* **d,** aPVT^NT^-NAc ChR2 stimulation is neither rewarding nor aversive and does not change locomotion. *EYFP (n = 15) and ChR2 (n = 13). Two-sided Welch’s t-test; preference score: t_(26.0)_ = 0.16, p = 0.872; distance: t_(20.3)_ = 1.63, p = 0.118.* **e,** aPVT^NT^-BNST ChR2 stimulation is aversive but does not change locomotion. *EYFP (n = 9-10) and ChR2 (n = 13). Two-sided Welch’s t-test; preference score: Welch t_(19.3)_ = 2.78, *p = 0.012; distance: t_(16.3)_ = 0.65, p = 0.525.* **f,** Optogenetic inhibition of aPVT^NT^-CeA projection does not significantly alter preference or locomotion in a real-time place preference assay. *Two-tailed Welch’s t-test. EYFP n = 8, NpHR n = 5; preference score t_(6.1)_ = 0.33, p = 0.755; distance t_(10.7)_ = 0.33, p = 0.747*.

**EXTENDED DATA FIGURE 5.**
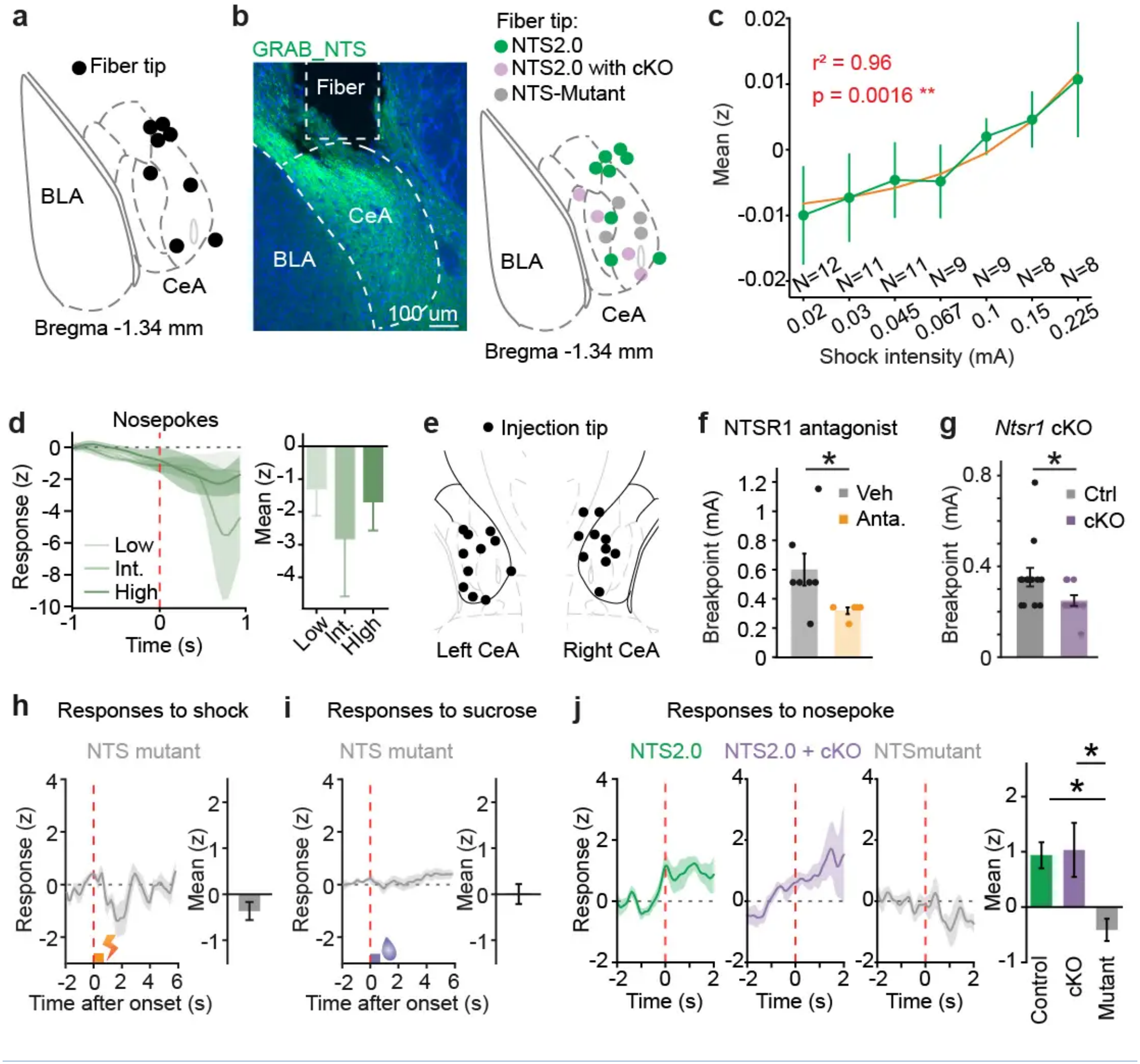
Validation and additional analysis for aPVT^NT^-CeA terminal calcium recording, CeA NT sensor recording, and CeA pharmacological manipulation. **a,** Optical fiber placement for aPVT^NT^-CeA terminal calcium recordings. **b,** Viral expression and optical fiber placement for CeA NT sensor recordings. **c,** aPVT^NT^-CeA calcium activity increases monotonically with footshock intensity across the escalating-shock session. *r² = 0.96, **p = 0.0016*. **d,** aPVT^NT^-CeA projections exhibit inhibitory responses during instrumental nosepokes across shock intensities. *n = 9, one-way repeated-measures ANOVA: F_(2,16)_ = 0.51, p = 0.608; Tukey’s post hoc: low vs intermediate, p = 0.602; low vs high, p = 0.965; intermediate vs high, p = 0.754.* **e,** Cannula placement for CeA pharmacological microinfusion. **f,** Blocking NTSR1 in the CeA reduced the punishment breakpoint intensity. Intra-CeA microinfusion of the NTSR1 antagonist SR48692 versus 0.1% DMSO vehicle. *Two-sided Welch’s t-test, t_(6.5)_ = 2.51, *p = 0.043* **g,** Deleting Ntsr1 bilaterally in the CeA lowers the shock intensity mice will tolerate to keep seeking sucrose. *Control (n = 13; 6 female, 7 male) and* Ntsr1 *cKO (n = 10; 5 female, 5 male), sexes pooled. Two-sided Welch’s t-test, t_(18.6)_ = 2.18, *p = 0.042.* **h,** Footshock did not evoke responses in the mutant sensor group. *One-sample exact permutation test against zero, n = 4, p = 0.25.* **i,** Sucrose consumption did not evoke responses in the mutant sensor group. *One-sample exact permutation test against zero, n = 3, p = 0.94.* **j,** *Nts* deletion in aPVT neurons did not affect NT release to active nosepokes in the CeA, while but NT mutant sensor showed no responses to active nosepokes durin the conflict task. *One-way ANOVA; F_(2,13)_ = 5.85, *p = 0.015; Tukey’s multiple comparisons: control vs. mutant *p = 0.02, CRISPR vs. mutant *p = 0.03, control vs. CRISPR p = 0.974*.

**EXTENDED DATA FIGURE 6.**
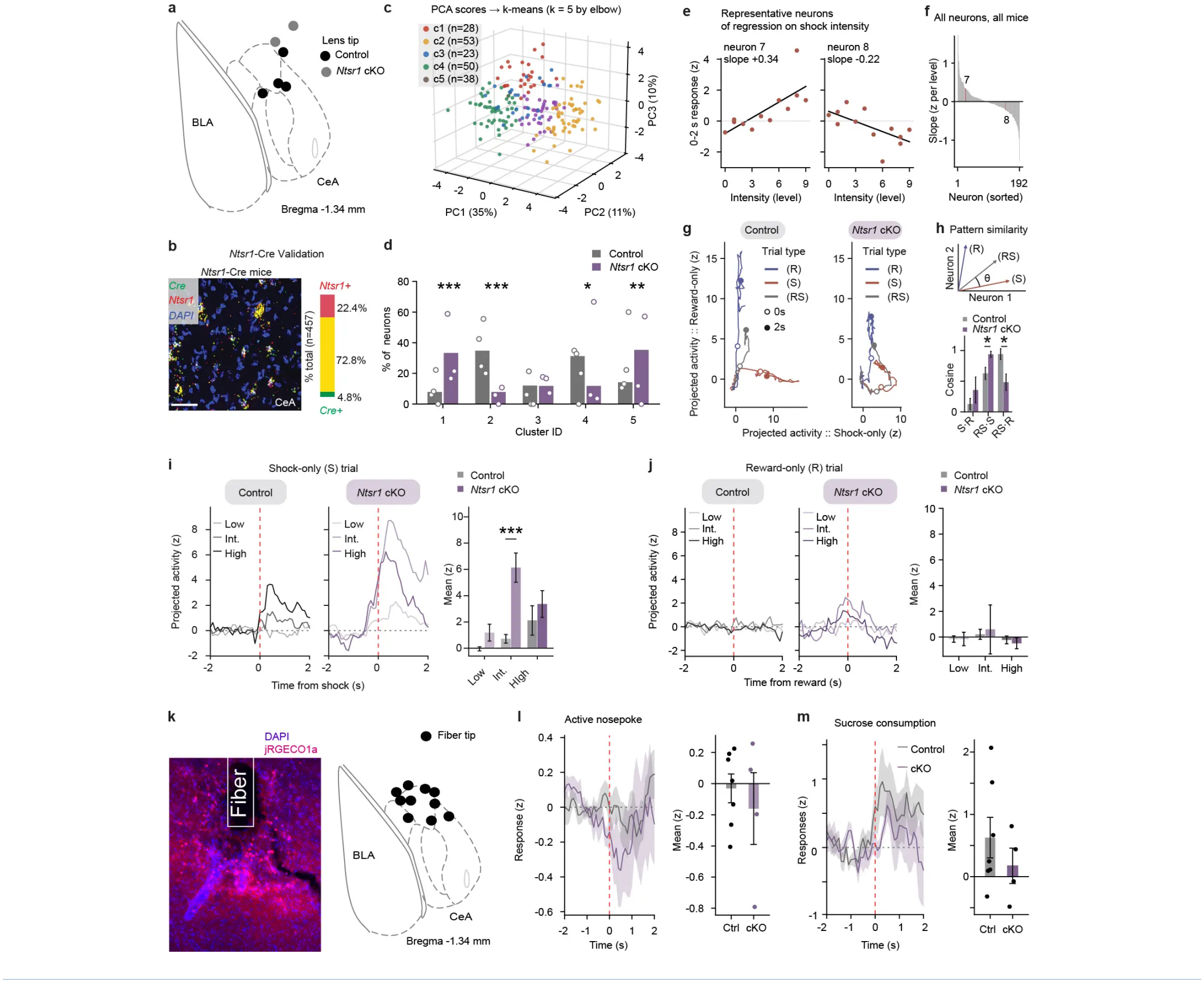
Validation and additional analysis for CeA miniscope calcium imaging in *Ntsr1*-Cre mice with CRISPR deletion of *Ntsr1*. **a,** GRIN lens placements for CeA miniscope recordings. **b,** *Ntsr1*-Cre labels *Ntsr1*-expressing CeA neurons. RNAscope for *Cre* and *Ntsr1* with DAPI; n = 457 cells, 72.8% co-expressed *Cre* and *Ntsr1*, 22.4% expressed *Ntsr1* alone and 4.8% *Cre* alone. **c,** Pooled CeA neurons fall into five response clusters. Concatenated, normalized responses to nosepoke, reward-only entry, shock-only shock and Reward-Shock entry were computed to PCA (13 PCs, 80% variance) and k-means, k = 5 by elbow. The first three PCs are shown. n = 192 neurons, 7 mice (control 141 neurons, 4 mice; *Ntsr1* cKO 51 neurons, 3 mice). **d,** Cluster composition differs between control and *Ntsr1* cKO mice when neurons are pooled, but not when mice are the unit. Dots, individual mice. *Fisher’s exact test of each cluster against all others, Holm-corrected: cluster 1 ***p = 0.0002, cluster 2 ***p = 0.0004, cluster 4 *p = 0.017, cluster 5 **p = 0.006, cluster 3 p = 1.0; pooled X^2^(4) = 40.4, p < 0.0001. With per-mouse cluster percentages as the unit, no cluster differed (exact permutation, n = 4 vs 3, all p ≥ 0.057).* **e, f,** Construction of the shock-intensity coding dimension. Post-shock response (mean z, 0-2 s) of two representative neurons plotted against shock intensity level. Each point is one Shock-only trial (n = 12 trials, one control mouse); line, least-squares fit; slopes +0.34 and -0.22 z per level. **e,** Regression slopes of all recorded neurons (n = 192, 7 mice), sorted; red, the neurons shown in **f**. Within each mouse, slopes are scaled to unit length to define that mouse’s shock-intensity axis, and each Shock-only trial is projected onto weights computed from the remaining Shock-only trials. **g,** Population activity trajectories projected onto the shock- and reward-coding dimensions during each trial type in control and *Ntsr1* cKO mice. **h,** Cosine similarity of population activity patterns across trial types. *Ntsr1* deletion shifts the conflict (RS) population activity pattern toward the shock-only (S) activity pattern and away from the reward-only (R) activity pattern. *S·R: p = 0.460; RS·S: *p = 0.02; RS·R: **p = 0.007.* **i, j,** Population shock-intensity coding is greater in *Ntsr1* cKO on S trials. Intensity coding is population activity projected onto each mouse’s shock-intensity axis, defined by each neuron’s slope of its 0-2 s S response on intensity level. *Two-way ANOVA (treatment x intensity) with Šídák-corrected comparisons. S trials: treatment F_(1,56)_ = 15.75, ***p < 0.001; intensity F_(2,56)_ = 7.79, **p = 0.001; interaction F_(2,56)_ = 4.66, *p = 0.013. cKO vs control: low p = 0.122, intermediate ***p < 0.001, high p = 0.865. RS trials: treatment F_(1,165)_ = 40.66, ***p < 0.001; intensity F_(2,165)_ = 20.79, ***p < 0.001; interaction F_(2,165)_ = 6.45, **p = 0.002. cKO vs control: low p = 0.238, intermediate ***p < 0.001, high ***p < 0.001. R trials: treatment* F*_(1,40)_ < 0.01,* p *= 0.997; intensity* p *= 0.418; treatment x intensity* p *= 0.830.* **k,** Optic fiber placements for CeA^NTSR1^ fiber photometry recordings. **l, m,** *Ntsr1* cKO did not affect CeA^NTSR1^ responses to active nosepoke or sucrose consumption. *Ntsr1* cKO = 4 mice; Control = 7 mice. *Active nosepoke: Welch’s t-test, t_(4.0)_ = 0.52, p = 0.63. sucrose consumption: t_(6.5)_ = 1.05, p = 0.32*.

**EXTENDED DATA FIGURE 7.**
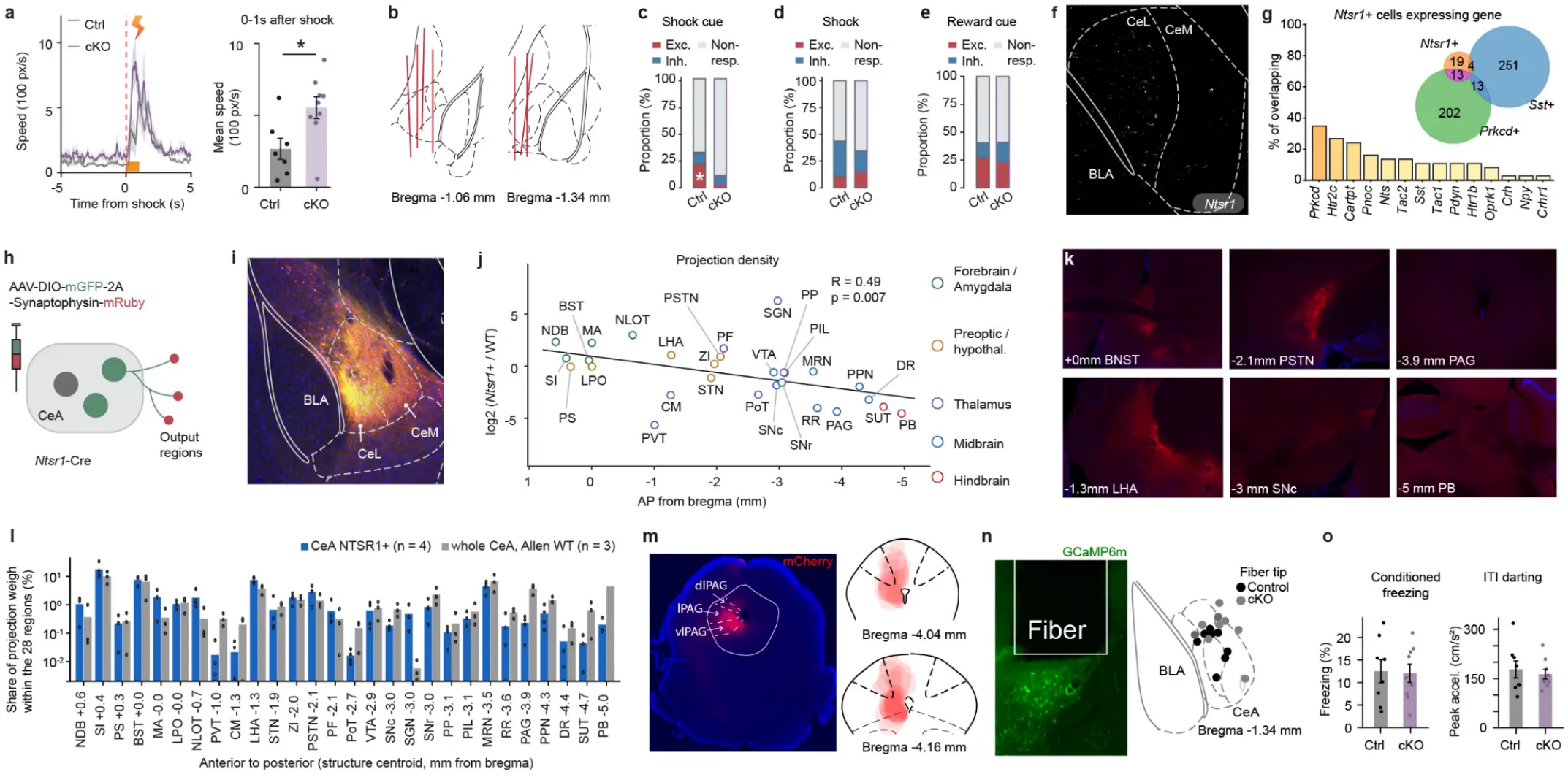
Molecular identity and brain-wide output of CeA^NTSR1^ neurons. **a,** Bilateral *Ntsr1* deletion enhances footshock-induced locomotor speed during footshock delivery. Orange bar indicates the duration of footshock delivery. *Unpaired two-tailed t-tests; mean speed 0-1 s after shock onset: t_(14)_ = 2.65, *p = 0.019.* **b,** Histological verification of Neuropixels probe in the CeA. **c,** *Ntsr1* deletion reduces the proportion of CeA neurons excited by shock-predictive cues. *Fisher’s exact test with Holm-adjusted Fisher **p = 0.009.* **d,** Proportions of CeA neurons excited, inhibited or non-responsive to footshock are not different in control and *Ntsr1* cKO mice. *Fisher’s exact test, p = 0.286.* **e,** Proportions of CeA neurons excited, inhibited or non-responsive to sucrose-predictive cues are not different in control and *Ntsr1* cKO mice. *Fisher’s exact test, p = 0.7759.* **f,** *Ntsr1*-expressing neurons are predominantly localized to the lateral subdivision of the CeA. CeL, lateral subdivision of the CeA; CeM, medial subdivision of the CeA; BLA, basolateral amygdala. **g,** Percentage of *Ntsr1*+ CeA cells co-expressing top 14 marker gene from the scRNA-seq dataset from Wang et al. (GSE213828), ranked (bars), and overlap of *Ntsr1*+, *Prkcd*+ and *Sst*+ populations (Venn). n = 36 *Ntsr1*+, 228 *Prkcd*+ and 268 *Sst*+ cells; 13 of 36 *Ntsr1*+ cells (36.1%) co-expressed *Prkcd* and 4 of 36 (11.1%) co-expressed *Sst*, with 19 of 36 (52.8%) expressing neither. Co-expression with the remaining markers ranged from 27% (*Htr2c*) to 3% (*Crhr1*). **h,** Schematic of the viral strategy for cell-type-specific anterograde tracing of CeA^NTSR1^ neurons in *Ntsr1*-Cre mice. **i,** Representative histological image showing expression of membrane-bound GFP and synaptophysin-mRuby in the CeA. **j,** CeA^NTSR1^ neurons preferentially project to anterior brain structures relative to the broader CeA population. Relative projection density is expressed as the log2-transformed ratio of normalized projection weights between CeA^NTSR1^ neurons (n = 4 mice) and the broader CeA population obtained from the Allen Mouse Brain Connectivity Atlas (n = 3 injections). Colors indicate anatomical divisions. **k,** Representative images of synaptophysin-mRuby+ terminals (red) with DAPI (blue) in BST (+0.0 mm), LHA (-1.3 mm), PSTN (-2.1 mm), SNc (-3.0 mm), PAG (-3.9 mm) and PB (-5.0 mm); anteroposterior position of each section relative to bregma. **l,** Share of total axon fluorescent signal in each of 28 target regions with each region’s labelled volume estimated as its structure-wide area fraction x its Allen CCF volume. Regions ordered by the anteroposterior centroid of the structure. Dots, individual mice and injections. n = 4 *Ntsr1*-Cre mice and n = 3 whole-CeA wild-type injections (Allen Mouse Brain Connectivity Atlas). *NDB, diagonal band nucleus; SI, substantia innominata; PS, parastrial nucleus; BST, bed nuclei of the stria terminalis; MA, magnocellular nucleus; LPO, lateral preoptic area; NLOT, nucleus of the lateral olfactory tract; PVT, paraventricular nucleus of the thalamus; CM, central medial nucleus of the thalamus; LHA, lateral hypothalamic area; STN, subthalamic nucleus; ZI, zona incerta; PSTN, parasubthalamic nucleus; PF, parafascicular nucleus; PoT, posterior triangular thalamic nucleus; VTA, ventral tegmental area; SNc, substantia nigra, compact part; SGN, suprageniculate nucleus; SNr, substantia nigra, reticular part; PP, peripeduncular nucleus; PIL, posterior intralaminar thalamic nucleus; MRN, midbrain reticular nucleus; RR, midbrain reticular nucleus, retrorubral area; PAG, periaqueductal gray; PPN, pedunculopontine nucleus; DR, dorsal nucleus raphe; SUT, supratrigeminal nucleus; PB, parabrachial nucleus.* **m,** Injection site for anterograde AAV-Flpo mixed with AAV-hSyn-mCherry with DAPI (blue). **n,** Representative optical fiber placement over the CeA for fiber photometry, with GCaMP6m expression (green) in CeA^NTSR1^ neurons. **o,** Control and Ntsr1 cKO mice exhibit no significant differences in tone-induced freezing (left) or darting during ITI (right) during photometry recordings. Control n = 8 and cKO n = 9 mice. Welch’s t-test: tone freezing, t_(13.7)_ = 0.14, p = 0.89; ITI darting, t_(11.2)_ = 0.5, p = 0.63.

## Notes

### Competing Interest Statement

The authors have declared no competing interest.

